# Interspecies skeletal reconstitution uncouples control of organ shape and size

**DOI:** 10.64898/2026.12.19.775487

**Authors:** Sicong Wang, Lucia Ichino, Tiffany Chern, Jaaved Mohammed, Saman Tabatabaee, Tomek Swigut, Fabian P. Suchy, Nathan Hidajat, Raquel Fueyo, Mervenaz Koska, Carsten T. Charlesworth, Hiromitsu Nakauchi, Joanna Wysocka

**Author notes:** Correspondence (H.N.), (J.W.).

## Abstract

Remarkable morphological diversity across mammals reflects variation in both skeletal shape and size, yet whether these traits are coordinately or independently regulated remains unclear. Here we developed a rat–mouse interspecies chimera system in which reducing *Sox9* dosage in the host embryo promotes donor cell dominance during mandible development. This strategy enabled reciprocal reconstitution of a rat mandible in a mouse (“rat mini jaw”) and a mouse mandible in a rat (“mouse mega jaw”). In both directions, reconstituted mandibles preserved donor species shape in a chimerism-dependent manner while scaling to the size of the host species, demonstrating that skeletal shape and size can be uncoupled. Single cell transcriptomic analyses revealed that donor-intrinsic developmental gene programs were broadly preserved, whereas housekeeping gene programs associated with proliferation, growth and metabolism underwent extensive remodeling in donor cells. This transcriptional adaptation was accompanied by adjustment of donor cell proliferation dynamics and developmental tempo to the host species. Mechanistically, the host environment modulated E2F4 nuclear abundance in donor cells, with increased nuclear E2F4 promoting cell cycle acceleration. Together, these findings reveal distinct regulatory logic underlying skeletal shape and size, with shape governed predominantly by cell intrinsic programs and size strongly influenced by the developmental environment.

## Main

From Darwin’s finches to narwhals and anteaters, evolutionary diversification of the vertebrate facial skeleton encompasses profound variation in both shape and size^1–3^. These morphological differences enable dietary specialization, sensory and vocal innovation, and the expansion of vertebrates into diverse ecological niches across the globe^4–9^. However, because skeletal shape and size frequently diverge together^10,11^, it remains unclear whether they are governed by shared or distinct regulatory mechanisms.

The majority of the vertebrate facial skeleton including facial bone, cartilage and connective tissue, originates from the Cranial Neural Crest Cells (CNCCs) and its derivative mesenchyme^12,13^, as was first demonstrated by Nicole Le Douarin’s seminal avian interspecies chimera experiments^14–17^. By grafting neural tube fragments between distinct avian species, subsequent studies have established an elegant experimental framework for understanding cellular origins of beak size and morphology, again highlighting the central role of neural crest and cranial mesenchyme^18–21^. Inspired by these seminal experiments, we aimed to extend this approach to a mammalian interspecies chimera system to address a fundamental question: are skeletal shape and size coordinately or independently regulated? To answer this, we sought to reconstitute a facial bone of one mammalian species inside the embryo of another, choosing the jaw — a principal site of adaptation to diet and feeding strategy, and a structure whose shape and size vary markedly across mammals. Mouse (*Mus musculus*) and rat (*Rattus norvegicus*) offer the most tractable mammalian pair for this purpose: injecting pluripotent stem cells of one species into blastocysts of the other reliably yields interspecies chimeras, albeit with low chimerism due to the xenogeneic barriers ^22–25^ ^26,27^. The two species diverged approximately 20 million years ago^28,29^, substantially differ in overall body size ^28^, and – as we document in this study – exhibit species-specific changes in jaw shape.

Here, we establish a transcription factor dosage tuning strategy that enables successful reconstitution of a rat mandible within a mouse body (“rat mini jaw”) and, reciprocally, a mouse mandible within a rat body (“mouse mega jaw”). Strikingly, the shape of the reconstituted mandible is preserved in a chimerism-dependent manner toward that of the donor species, whereas its size adapts to the host species. The successful reconstitution of mandibles in both directions demonstrates that the control of organ shape and size can be uncoupled. Transcriptomic comparison of cranial mesenchyme developing in physiological versus xenogeneic environments reveals a clear division of regulatory logic. Species-specific differences in expression of developmental genes, particularly those involved in lineage identity and patterning, are broadly preserved in a xenogeneic environment. In contrast, ‘housekeeping’ genes associated with cell cycle, ribosome biogenesis, RNA processing, and metabolism change expression in a xenogeneic environment, accompanied by adaptation of proliferation dynamics and developmental tempo of donor cells to the host embryo. Mechanistically, we reveal E2F4, a transcription factor that regulates cell cycle-related housekeeping genes, changes its nuclear abundance in donor cells in response to the xenogeneic environment. Moreover, increasing nuclear abundance of E2F4 is sufficient to change cell proliferation dynamics of cranial mesenchyme. Together, these findings demonstrate that skeletal shape is governed predominantly by cell intrinsic, genetically encoded programs, whereas cell division speed, developmental tempo and organ size are strongly influenced by the surrounding embryonic environment.

### *Sox9* dosage manipulation facilitates competitive colonization of the mandible by the donor cells

Xenogeneic barriers between cells of different species limit high donor cell contribution in mammalian interspecies chimeras, preventing efficient organ reconstitution from donor cells^26,27,30,31^. One previously described strategy to increase donor cell contribution to a specific organ is to ablate host progenitor cells essential for organ formation^22–25,32,33^. As an initial proof-of-concept for facial bone reconstitution in chimeras, we first implemented the progenitor ablation approach in an intraspecies setting using m>m chimeras. To standardize nomenclature throughout the manuscript, we designate chimeras generated by injecting donor embryonic stem cells (ESCs) from the species x into host blastocysts of species y as “x>y” chimeras. For example, when we inject mouse ESCs into mouse blastocysts, we refer to the resulting chimeras as ‘m>m’ chimeras. We initially attempted to reconstitute the entire facial skeleton by using host embryos in which host neural crest progenitors were ablated. Expression of diphtheria toxin subunit A (DTA) in Wnt1-Cre2 lineages^34^ resulted in the loss of the entire head region at E14.5, indicating highly efficient ablation of neural crest derivatives (**Fig. S1A**). However, injecting wild type mouse ESCs into Wnt1-Cre2^Tg/+^, R26^DTA/+^ mouse embryos failed to restore normal craniofacial morphology, even though the facial tissue and midbrain were enriched for donor cells (**Fig. S1A**). These observations suggest that, even in the intraspecies context compatible with high systemic chimerism, donor cells do not provide sufficient number of neural crest progenitors to sustain proper craniofacial morphogenesis. We therefore hypothesized that successful facial skeletal reconstitution may require an alternative strategy that preserves the host neural crest progenitor pool while enhancing the competitive advantage of donor cells at later CNCC differentiation stages.

To achieve this, we focused on the lower jaw and devised a new approach to create a “mandible niche” by tuning levels of a key dosage-sensitive transcription factor, SOX9, in the host mouse embryo. *Sox9* heterozygosity is associated with a skeletal birth defect called Pierre Robin Sequence (PRS) manifesting in micrognathia^35–39^. High mandible sensitivity to *Sox9* dosage is underscored by selective sensitivity of key SOX9 target genes associated with extracellular matrix remodeling and chondrogenic entry of cranial mesenchyme^40^. Moreover, heterozygous *Sox9* deletion in neural crest derivatives using Wnt1-Cre (Wnt1-Cre2^Tg/+^, *Sox9*^flox/+^) is sufficient to recapitulate the major manifestations of PRS^37^. For simplicity, we refer to these animals as PRS mice. We hypothesized that in the context of m>PRSm chimeras, wild-type donor cells would possess differentiation advantage over the PRS host cells, thereby facilitating competitive colonization of the mandible.

To test this, we injected EGFP labeled mouse ESCs into blastocysts obtained from crosses between Wnt1-Cre2^Tg/+^ and *Sox9*^flox/flox^ mice (**Fig. 1A**). Analyses of cell proliferation and apoptosis from E11.5 m>PRSm chimeras showed no significant differences between donor (*Sox9* WT) and host (*Sox9* heterozygous) cells (**Fig. S1B**), indicating that modulation of *Sox9* dosage had no major effect on mesenchyme proliferation or survival at this stage. We next examined mesenchymal condensation, a process in which initially dispersed, loosely organized mesenchymal cells, converge into discrete, high-density clusters^41–44^. In the mouse mandible primordium, this process begins around E11.5 and is accompanied by local upregulation of specific collagens and other extracellular matrix proteins^43–46^, many of which are encoded by genes that are directly regulated by SOX9^40^. To examine if higher *Sox9* expression in the donor cells confers condensation advantage, we measured donor-cell chimerism specifically within the condensate and compared it to adjacent non-condensing regions (**Fig. 1B** and **Fig. S1C, D**). Quantitative analysis of first branchial arch in m>PRSm chimeras revealed a significant increase in donor cell chimerism within the condensate relative to neighboring non-condensing tissue (**Fig. 1C**).

**Figure 1.**
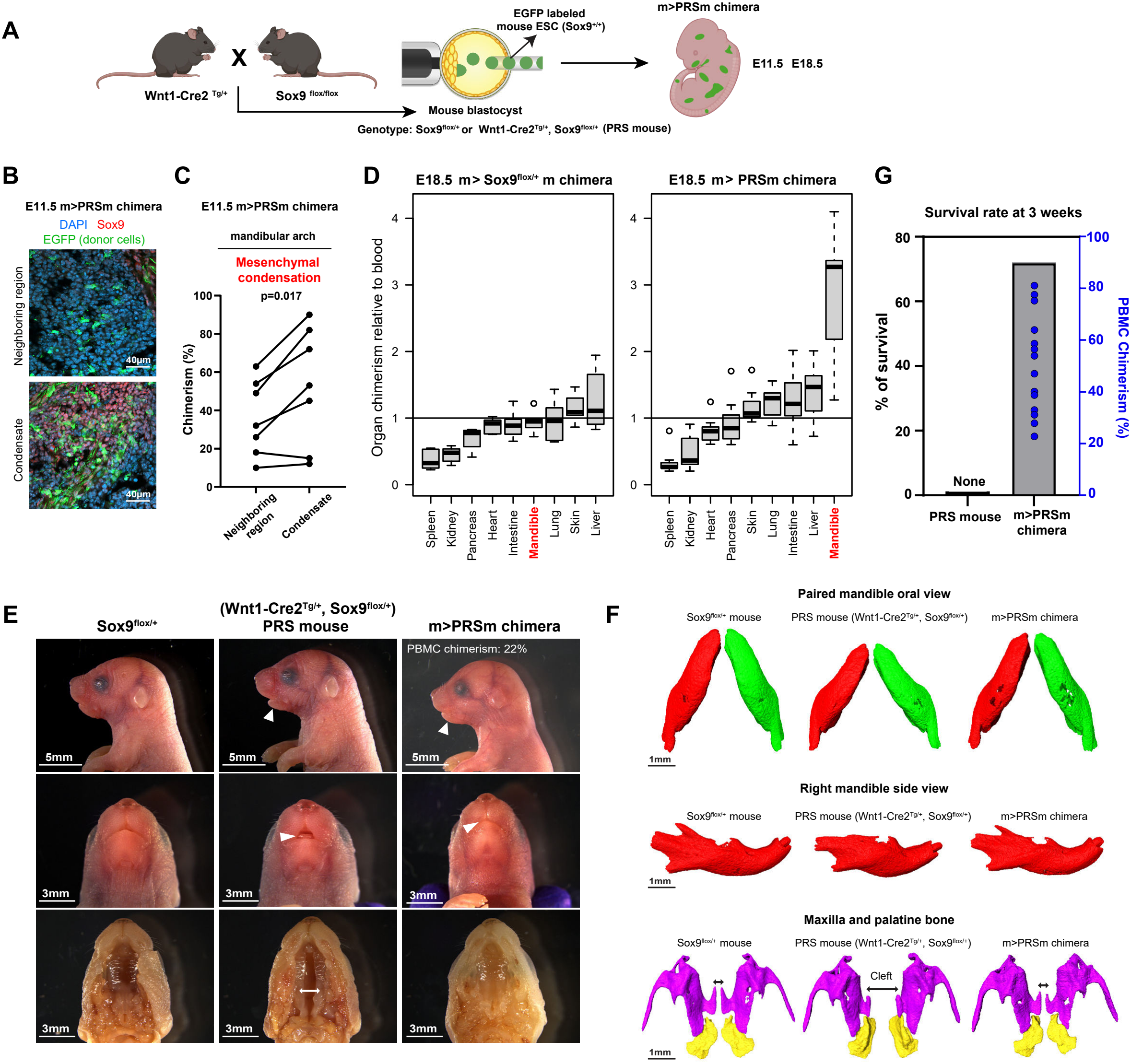
Sox9 dosage-dependent mandibular niche facilitates rescue of craniofacial malformations in intraspecies chimeras. **(A)** Schematic of mouse-to-mouse (m>m) chimera generation and analysis strategies. EGFP labeled mouse ESCs are injected into non-labeled mouse blastocysts collected from Wnt1-Cre2^Tg/+^ and *Sox9*^flox/flox^ cross. The Wnt1-Cre2^Tg/+^, *Sox9*^flox/+^ embryos recapitulate key manifestations of the Pierre Robin Sequence in humans and are thus referred to as PRS mouse embryos. Chimeras are analyzed at two different embryonic stages (E11.5 and E18.5). **(B)** Tissue sections of the mandibular arch from E11.5 m>PRSm chimeras stained for DAPI, EGFP (donor mouse cells) and SOX9. A representative condensed region (SOX9+) and a neighboring non-condensed region (SOX9-) are shown. (See Fig. S1D for images with individual channels). **(C)** Analysis of donor chimerism in the mesenchymal condensate and the neighboring region of the mandibular arch in E11.5 m>PRSm chimeras. Statistical significance was assessed using paired two tailed t-test. **(D)** Chimerism analysis of nine organs from m> *Sox9*^flox/+^ m and m>PRSm chimeras. Organ chimerism is normalized to Peripheral Blood Mononuclear Cells (PBMC) chimerism. In the boxplot, the center line denotes the median, the box represents the interquartile range (25th–75th percentiles), and whiskers extend to the minimum and maximum values. Points beyond the whiskers represent outliers. The chimerism is determined by ddPCR. **(E)** Side views, oral views (before and after removing the entire lower jaw and tongue) from E18.5 mouse (left), PRS mouse (Wnt1-Cre2^Tg/+^, *Sox9*^flox/+^) (middle) and m>PRSm chimera (right). Embryo genotypes are annotated for each animal. White arrowheads point to the small lower jaw and open mouth in PRS embryo, and the rescue observed in m>PRSm chimeras. Cleft palate is indicated by the double arrowhead line. **(F)** 3D reconstructed micro-CT images showing paired mandibles, right mandibles and integrated maxilla and palatine bones from embryos with the indicated genotypes. **(G)** Survival rate and PBMC chimerism of m>PRSm chimeras at 3 weeks post-weaning.

Given this preferential contribution of donor cells to the mandible primordium at E11.5, we next assessed donor chimerism at a later developmental stage, E18.5, by which time the mandible has undergone ossification and its overall shape has been established^37,47^. m>PRSm chimeras displayed bright EGFP⁺ signal throughout the mandible at E18.5, whereas m>*Sox9*^flox/+^ m chimeras exhibited only patchy EGFP⁺ contribution (**Fig. S2A**). Transverse sections further revealed that in m>PRSm chimeras, the entire mandible was predominantly EGFP⁺, encompassing both the SOX9⁺ periosteum and the SOX9⁻ osteogenic cells (**Fig. S2B, C**). In contrast, in control *Sox9*^flox/+^ hosts, the mandible consisted of a mixture of EGFP⁺ donor cells and EGFP⁻ host cells (**Fig. S2B, C**). Organ chimerism analysis across nine organs from multiple chimeras with varying levels of systemic chimerism showed that the mandible consistently exhibited the highest donor chimerism in the PRS host, whereas mandibles from control *Sox9*^flox/+^ hosts did not display a notable donor cell advantage (**Fig. 1D** and **Fig S2D**). Together, these findings demonstrate that reducing *Sox9* dosage in host embryos enables wild-type donor cells to dominate the mandible.

### Low systemic donor chimerism is sufficient to rescue PRS manifestations and viability

PRS embryos exhibited a shortened mandible, and 43% developed cleft palate, recapitulating the major manifestations observed in patients^35,39^ (**Fig. 1E** and **Fig. S2E**). We next asked whether wild-type donor cells could rescue the developmental defects of PRS embryos in m>PRSm chimeras, and what minimal level of systemic chimerism is sufficient for the phenotypic rescue. We quantified systemic donor chimerism using peripheral blood mononuclear cells (PBMCs), a tissue in which SOX9 does not play a significant developmental role, thereby providing an unbiased proxy for overall donor contribution^48,49^. Strikingly, an m>PRSm chimera with 22% PBMC chimerism was sufficient to rescue the PRS-associated phenotypes at the gross morphological level (**Fig. 1E**). Three-dimensional (3D) microCT reconstruction further demonstrated restoration of both mandible shape and size in m>PRSm chimeras (**Fig. 1F**), accompanied by a significant reduction in cleft palate incidence (**Fig. 1F and Fig. S2E**). As previously described^37^, PRS embryos don’t survive beyond three weeks (**Fig. 1G**). We therefore tested whether m>PRSm chimeras could extend postnatal viability. Approximately 70% of m>PRSm chimeras survived beyond three weeks, with PBMC chimerism varying across individuals but consistently exceeding 20% (**Fig. 1G**).

### Chimerism dependent restoration of mandible shape

To quantitatively evaluate mandible shape, we placed 18 landmarks on each 3D-reconstructed mandible, with each landmark defined by (x, y,z) coordinate (**Fig. S2F**). Collectively, the relative positions of these 18 landmarks provide a global representation of mandible shape. Multidimensional scaling (MDS) was then used for dimensionality reduction and data visualization (**Fig. S2F**). MDS analysis of mandible shape across wild-type embryos, PRS embryos, and m>PRSm chimeras revealed a chimerism-dependent shift from PRS mandible shape toward that of the wild-type mice (**Fig. S2G**). Remarkably, mandible dysmorphology was largely corrected when PBMC chimerism exceeded approximately 20% (**Fig. S2G**), consistent with our data from postnatal chimeras showing that ∼20% systemic chimerism was sufficient to rescue PRS associated lethality. Together, these results highlighted the remarkable plasticity of cranial mesenchyme, showing that even a modest proportion of wild-type donor cells in the chimera can repopulate the “mandible niche” and restore normal development.

### Pre-neonatal mouse and rat facial skeletons differ in both size and shape

Following the successful reconstitution of the mouse mandible in PRS mouse hosts, we sought to extend this approach to interspecies mandible reconstitution, focusing on mouse (Mus musculus) and rat (Rattus norvegicus), which diverged approximately 20 million years ago but remained compatible to form interspecies chimeras^22^. We began by characterizing differences in the size and shape of their facial skeletons. At their latest embryonic stages (E18.5 for mouse and E21.5 for rat), rat embryos were larger than mouse embryos (**Fig. S3A**), and skeletal staining showed that rat craniofacial bones are approximately twofold larger than those of mice in 2D projections (**Fig. S3B**). Detailed quantification of the mandible revealed that rat mandibles were approximately threefold larger in volume than mouse mandibles, consistent with their greater length and height (**Fig. S3C**).

Since quantitative comparative analysis of the mouse and rat facial bone shape has not been previously reported, we used micro-CT and morphometric analysis with MeshMonk^50,51^ to compare facial bone shape between the two species at their respective terminal gestational stages (**Fig. S3D**). As expected, the overall organization of the facial skeleton was conserved between mouse and rat, and the homologous bones (each highlighted in distinct color) were readily identifiable in both species (**Fig. S3E**). However, quantitative analysis revealed substantial morphological divergence across all bones examined (all comparisons, p-value< 1x 10^-6^), with rat bones, exhibiting region-specific protrusions (red) and depressions (blue) relative to mouse (**Fig. S3F** and **Video S1-S5**). We examined mandibles in detail and identified the posterior region as the area of greatest morphological divergence between mouse and rat (**Fig. S3G**). Specifically, rat mandibles displayed a smaller angle between the coronoid and condylar processes (angle 1), but a greater angle between the condylar and angular processes (angle 2), compared with mouse mandibles (**Fig. S3H**). Rat mandibles also exhibited a longer coronoid process (A normalized to B, ratio 1) and a wider angular process (C normalized to D, ratio 2) than mouse mandibles (**Fig. S3H**). Together, these analyses demonstrated that mouse and rat mandibles differ substantially in both size and shape.

### Reconstitution of the rat mandible in the mouse

Xenogeneic barriers between rat and mouse impose a strong constraint on rat chimerism in r>m chimeras, with embryos exhibiting systemic chimerism above ∼15% often failing to survive past mid-gestation^26^. However, the robust rescue observed in m>PRSm chimeras at ∼20% of systemic chimerism encouraged us to reconstitute a rat mandible in the mouse. We injected tdTomato labeled rat ESCs into blastocysts obtained from crosses between Wnt1-Cre2^Tg/+^ and *Sox9*^flox/flox^ mice (**Fig. 2A**). The mandible reconstitution was challenging (**Fig. 2B**). Among the 337 injected blastocysts, we obtained 6 r>PRSm chimeras that exhibited rescue of the PRS phenotype defined by the following criteria: (1) high donor rat chimerism in the mandible, as indicated by strong tdTomato signal; and (2) rescue of the shortened mandible phenotype, accompanied by mouth closure (**Fig. 2C**). We refer to these six reconstituted rat mandibles as ‘rat mini jaws’.

**Figure 2.**
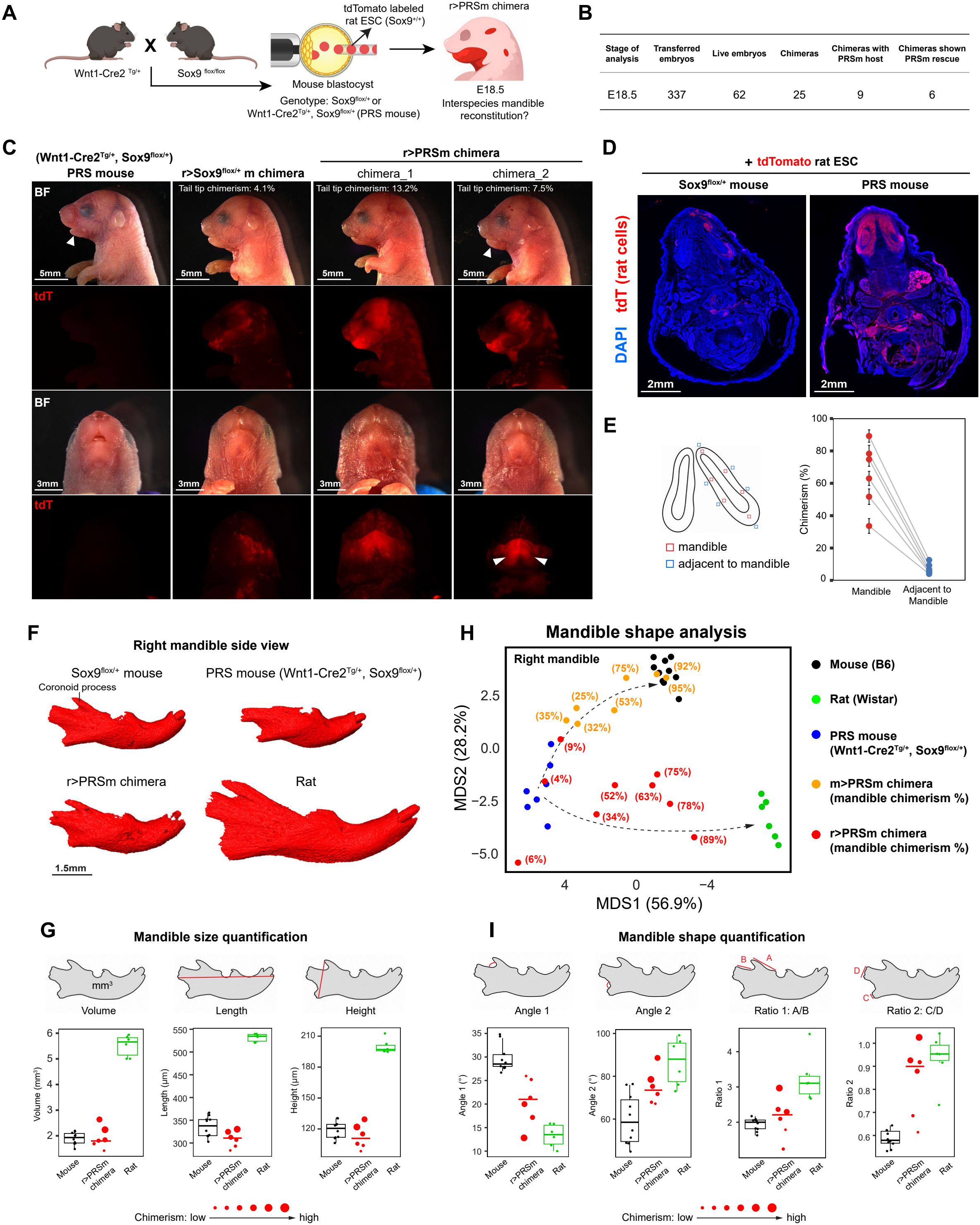
Generation of rat mini jaws in mouse hosts. **(A)** Schematic of rat-to-mouse (r>m) chimera generation. tdTomato labeled rat ESCs are injected into non-labeled mouse blastocysts collected from Wnt1-Cre2^Tg/+^ and *Sox9*^flox/flox^ cross, and resulting chimeras analyzed at E18.5. **(B)** Summary of embryo manipulation results for the generation of r>PRSm chimeras. **(C)** Side views and oral views of heads from E18.5 PRS embryo (leftmost column) and r>m chimeras (right three columns). Embryo genotypes are annotated for each animal. White arrowheads point to the small lower jaw in *Sox9* heterozygous embryo, and the rescue observed in interspecies chimeras. **(D)** Transverse section of E18.5 r>m chimeras stained for DAPI and tdT (donor rat cells). **(E)** Quantification of chimerism of the mandible and its adjacent tissues in six phenotypically rescued r>PRSm chimeras. Twelve regions were selected from each tissue section for quantification of chimerism. A schematic illustrating the region selection strategy is shown. **(F)** 3D reconstructed micro-CT images showing right mandibles from indicated embryos, shown at their relative sizes. The genotype of each embryo or chimera is annotated above the bone. **(H)** Multidimensional scaling (MDS) analysis of right mandible shape divergence across embryos from five experimental conditions, as indicated (corresponding analysis of the left mandibles are shown in Fig. S4B). For this analysis, the mandibles were scaled to the same size to facilitate shape comparisons. Values in parentheses indicate mandible chimerism of each m>PRSm chimera and each r>PRSm chimera. **(G, I)** Comparison of mandible size (G) and shape (I) among mouse, r>PRSm chimera, and rat. Schematics illustrating each size and shape metric are shown above the corresponding quantification.

In r>PRSm chimeras, high donor chimerism was restricted to the mandible, whereas other regions of the head exhibited low chimerism (**Fig. 2C**). In contrast, in *Sox9*^flox/+^ mouse hosts, tdT⁺ rat cells contributed minimally throughout the head, indicating that niche opening is required for interspecies mandible reconstitution (**Fig. 2C**). Transverse sections confirmed that the mandible in r>PRSm chimeras were predominantly composed of tdT^+^ rat cells, whereas rat cell contribution to mandible remained minimal in r>*Sox9*^flox/+^ m chimera (**Fig. 2D** and **Fig. S4A**). Quantification of chimerism in the mandible and adjacent tissues of the six rat mini jaws revealed high donor chimerism in the mandible (up to 90%) but low chimerism in surrounding tissues (<15%) (**Fig. 2E**).

### Reconstituted rat mandibles preserve rat shape in chimerism-dependent manner, while scaling to mouse size

We next analyzed the shape and size of the six rat mini jaws. 3D microCT reconstructions revealed restored mandible development in r>PRSm chimeras, as evidenced by rescue of the shortened mandible phenotype and restoration of the coronoid process (**Fig. 2F**). Strikingly, the reconstituted rat mandible was comparable in size to wild-type mouse mandible (**Fig. 2F**). Quantitative analysis further showed that the reconstituted rat mandibles were similar to wild-type mouse mandibles in volume, length, and height (**Fig. 2G**).

To examine shape, we first sought to obtain a global overview of mandible morphology across different conditions. To do so, we scaled mandibles from all conditions to the same size and performed MDS analysis (**Fig. S2F**). Consistent with their obvious shape differences, wild-type mouse, PRS mouse and wild-type rat mandibles clearly separated on the MDS plot (**Fig. 2H** and **Fig. S4B,** black, blue and green dots). Interestingly, in the r>PRSm chimeras with mandible chimerism > 34%, the mandible shape shifted away from both the PRS host and wild-type mouse, and moved towards the wild-type rat in a chimerism dependent manner, with higher mandible chimerism associated with greater resemblance to rat mandible shape (**Fig. 2H** and **Fig. S4B,** red dots). This was in contrast to the m>PRSm chimeras, which shifted toward the wild-type mouse (**Fig. 2H** and **Fig. S4B,** orange dots). Quantification of four mandible shape metrics further revealed chimerism dependent preservation of the rat mandible shape, with chimeras exhibiting the highest mandible chimerism displaying shape metrics most similar to wild-type rats (**Fig. 2I**). We note that the mandibles from r>PRSm chimeras did not precisely match the shape of wild-type rat mandibles, potentially because donor chimerism did not reach 100%. This represents an inherent limitation of interspecies chimeras, in which xenogeneic barriers restrict donor chimerism. Nonetheless, our results demonstrate that while the reconstituted rat mandible scales to the size of the mouse host, it preserves key aspects of rat shape in a chimerism-dependent manner.

### Reconstitution of the mouse mandible in the rat

The size of the reconstituted rat mandible adapted to its host mouse embryo. However, such “rat mini jaws” could result either from active size adaptation or from impaired mandible growth in the xenogeneic environment. To distinguish between these possibilities, we performed the reciprocal experiment, reconstituting a mouse mandible in a rat host. If mandible size actively adapts to the host environment, we reason that this reciprocal experiment should generate an enlarged mouse mandible (“mouse mega jaw”).

We hypothesized that the *Sox9* dosage dependent mandible niche could provide a generalizable strategy for interspecies mandible reconstitution. We therefore sought to create a corresponding mandible niche in rat embryos by reducing *Sox9* gene dosage. Because *Sox9* is haploinsufficient in both mice and humans^52^, we reasoned that *Sox9* heterozygous knockout rats might not survive to establish a breeding colony. We therefore performed zygote genome editing by electroporating sgRNA/Cas9 ribonucleoprotein (RNP) complexes targeting rat *Sox9* into WT rat zygotes (**Fig. 3A**). By optimizing sgRNA and RNP dosage, we successfully generated *Sox9* heterozygous knockout rat embryos (see Methods for details). At E21.5, *Sox9*^+/-^ rat embryos exhibited shortened mandibles and an open-mouth phenotype (**Fig. S5A, B**), whereas other CNCC derived craniofacial bones were largely comparable to those of wild-type rats (**Fig. S5C**). This selective sensitivity of the mandible to *Sox9* dosage phenocopied the PRS mouse phenotype (compare **Fig. S5A, B** with **Fig. 1E, F**), motivating us to pursue mouse mandible reconstitution using *Sox9*^+/-^ rat embryos as hosts.

**Figure 3.**
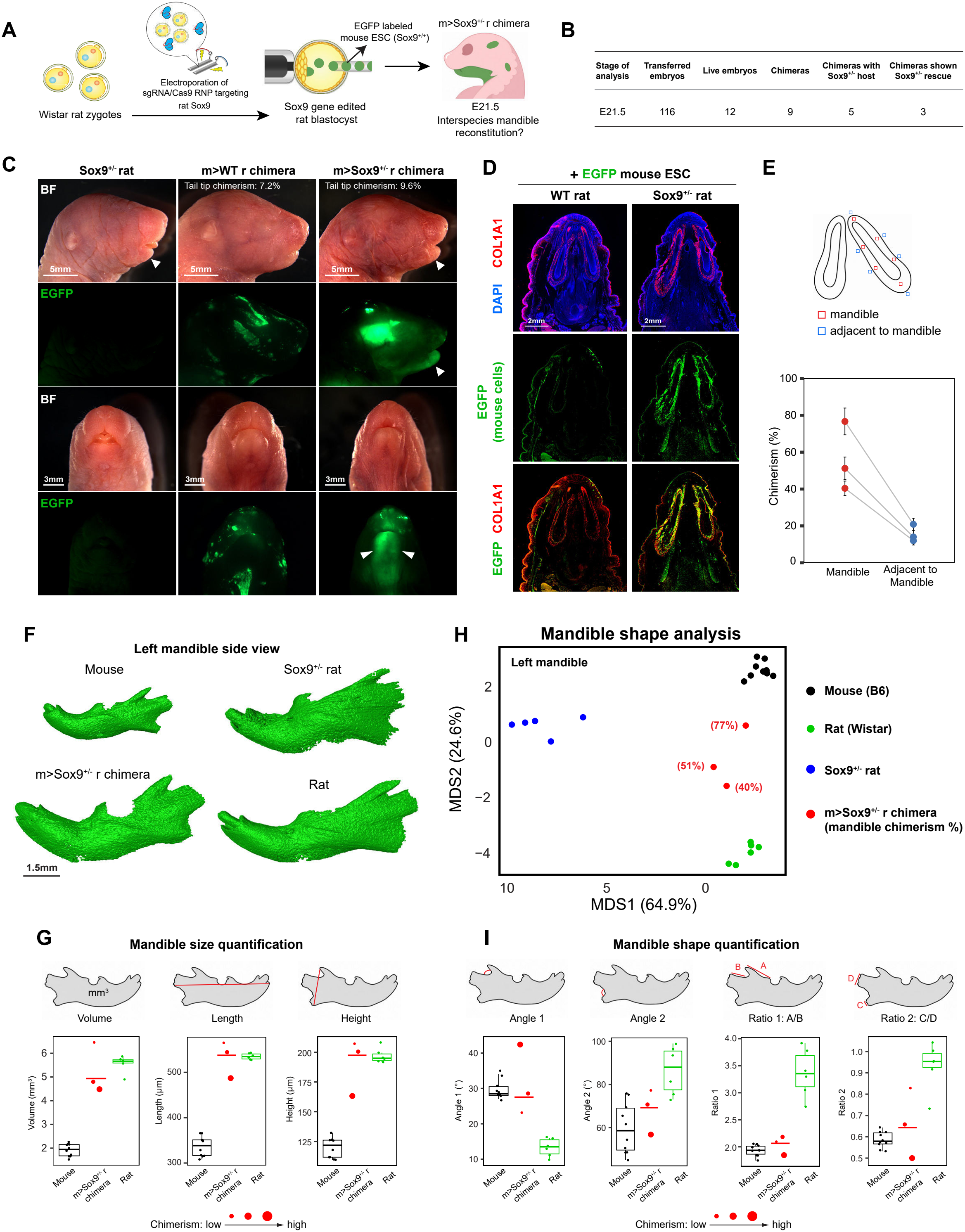
Generation of mouse mega jaws in rat hosts. **(A)** Schematic of mouse-to-rat (m>r) chimera generation. EGFP labeled mouse ESCs are injected into *Sox9* gene edited rat blastocysts, and the resulting chimeras are analyzed at E21.5. **(B)** Summary of embryo manipulation results for the generation of m>*Sox9*^+/-^ r chimeras. **(C)** Side views and oral views of heads from E21.5 *Sox9*^+/-^ rat embryo (leftmost column) and m>r chimeras (middle and right columns). Embryo genotypes are annotated for each animal. White arrowheads point to the small lower jaw in *Sox9* heterozygous KO embryo, and the rescue observed in interspecies chimeras. **(D)** Transverse section of E21.5 m>r chimeras stained for DAPI and EGFP (donor mouse cells) and COL1A1 (osteoblast in mandible). **(E)** Quantification of chimerism of the mandible and its adjacent tissues in three phenotypically rescued m>*Sox9*^+/-^ r chimeras. Twelve regions were selected from each tissue section for quantification of chimerism. A schematic illustrating the region selection strategy is shown. **(F)** 3D reconstructed micro-CT images showing left mandibles from indicated embryos, shown at their relative sizes. The genotype of each embryo or chimera is annotated above the bone. **(H)** Multidimensional scaling (MDS) analysis of left mandible shape divergence across embryos from four experimental conditions, as indicated (corresponding analysis of the right mandibles are shown in the Fig. S5E). For this analysis, the mandibles were scaled to the same size to facilitate shape comparisons. Values in parentheses indicate mandible chimerism of each m>*Sox9*^+/-^ r chimera. **(G, I)** Comparison of mandible size (G) and shape (I) among mouse, m>*Sox9*^+/-^ r chimera, and rat. Schematics illustrating each size and shape metric are shown above the corresponding quantification.

We injected EGFP labeled mouse ESCs into *Sox9* edited rat blastocysts and analyzed the resulting chimeras at E21.5 (**Fig. 3A**). Reconstitution was similarly challenging (**Fig. 3B**), with 116 transferred embryos yielded only three m>*Sox9*^+/-^ r chimeras at E21.5 that exhibited mandible rescue, as defined by two criteria: (1) enrichment of EGFP⁺ mouse cells in the mandible; and (2) rescue of the shortened mandible phenotype, accompanied by mouth closure. We termed the mouse mandibles reconstituted in these three chimeras “mouse mega jaws”. Mouse cells rarely contributed to the head of wild-type rat hosts (**Fig. 3C**, middle column), consistent with our previous observations^22^. In contrast, when the mandible niche was opened in *Sox9*^+/-^ rat hosts, mouse cells contributed extensively to the mandible (**Fig. 3C**, right column). Transverse sections further confirmed that, in m>*Sox9*^+/-^ r chimeras, COL1A1⁺ osteoblast cells were predominantly derived from EGFP⁺ mouse cells, whereas mouse cell contribution to COL1A1⁺ osteoblasts was negligible in m>WT r chimeras (**Fig. 3D** and **Fig. S5D**). Quantification of chimerism in the mandible and adjacent tissues of m>*Sox9*^+/-^ r chimeras revealed high donor chimerism in the mandible (up to 78%) but low chimerism in surrounding tissues (<20%) (**Fig. 3E**).

### Reconstituted mouse mandibles preserve mouse shape, while scaling to rat size

We reconstructed mandibles from wild-type mice and rats, *Sox9*^+/-^ rat, and m>*Sox9*^+/-^ r chimeras (**Fig. 3F**). Notably, the reconstituted mouse mandibles were comparable in size to wild-type rat mandibles (**Fig. 3F**). Quantitative analysis further showed that the reconstituted mouse mandibles were similar to wild-type rat mandibles in volume, length, and height (**Fig. 3G**). In contrast, MDS based shape analysis revealed that mandibles from m>*Sox9*^+/-^ r chimeras shifted away from both the *Sox9*^+/-^ rat host and wild-type rat and toward the wild-type mouse as donor chimerism increased (**Fig. 3H** and **Fig. S5E**). Quantification of four mandible shape metrics further revealed chimerism-dependent preservation of mouse mandible shape, with the chimera exhibiting the highest mandible chimerism displaying shape metrics most similar to those of wild-type mice (**Fig. 3I**).

Together, these results demonstrate that the reconstituted mouse mandible scales up to the size of the rat host while preserving key aspects of donor species’ shape in a chimerism-dependent manner. More importantly, the successful generation of “rat mini jaws” and reciprocal “mouse mega jaws” supports active adaptation of mandible size to the host environment, rather than impaired organ development in a xenogeneic environment. Meanwhile, the chimerism dependent preservation of donor species shape in both reciprocal experiments supports a predominantly cell intrinsic, genetically-encoded control of mandible shape.

### Characterizing cranial mesenchyme transcriptomes in mouse and rat embryos at single cell resolution

The preservation of donor species specific morphology alongside host-adapted size suggests that skeletal shape and size are regulated by partially uncoupled gene regulatory programs. To investigate the underlying molecular basis, we performed single-cell RNA sequencing (scRNA-seq) of mouse and rat embryos, as well as intraspecies and interspecies chimeras. Given that quantitative gene expression changes in CNCCs and their derivative cranial mesenchyme are thought to underlie much of the intra- and inter-species variation in facial morphology across vertebrates^53–58^ and that rat cranial mesenchyme has not been previously characterized, we first focused our attention on comparative analysis of the cranial mesenchyme transcriptomes between wild-type mouse and rat embryos. We examined mouse embryos at three consecutive developmental stages (E8.5 to E10.5), spanning CNCC delamination and migration to later cranial mesenchyme expansion^59^. Based on gross morphological criteria, at these stages rat embryos develop approximately two days behind the mouse (**Fig. 4A, B**). Accordingly, we also analyzed rat embryos from E10.5 to E12.5. Heads from both species were dissected, dissociated into single cells, and profiled using the PIP-seq platform^60^ (**Fig. 4A, B**).

**Figure 4.**
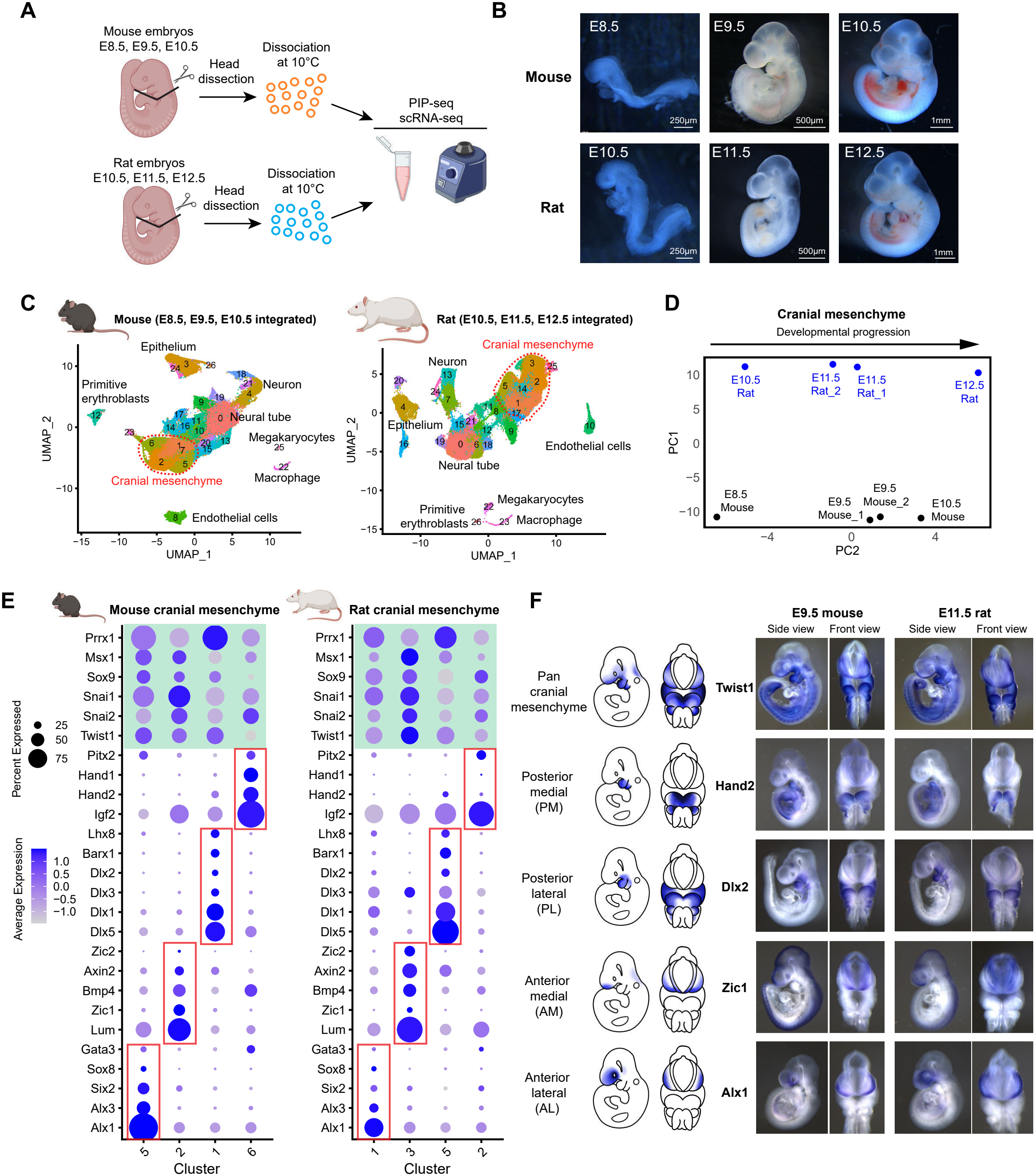
Characterizing cranial mesenchyme development in mouse and rat at single cell resolution. **(A)** Schematic of experimental setup. Mouse and rat embryos at three developmental stages were generated by natural mating. Heads from each embryo were dissected and subjected to single-cell RNA-seq. **(B)** Representative bright field images showing the morphology of mouse and rat embryos collected at three consecutive embryonic stages. **(C)** UMAP of scRNA-seq data showing all cell types identified in mouse (left panel) and rat (right panel) cranial tissues. Data from the three analysed mid-gestation stages were integrated for each species. **(D)** Principal component analysis (PCA) of pseudo-bulked transcriptome of cranial mesenchyme from mouse and rat embryos. Three stages were analyzed for each species. PC on the x-axis separates developmental progression and PC on the y-axis separates species difference. Each dot represents one embryo dissected at annotated developmental stage. **(E)** Dot plots showing the conserved cluster specific markers that separate mouse and rat cranial mesenchyme into four transcriptionally distinct subpopulations, conserved between the two species. Dot size: percentage of cells in which the gene was detected. Dot color: scaled average expression. **(F)** The four cranial mesenchyme subpopulations correspond to distinct spatial identities within the developing face. Whole mount in-situ hybridization of pan mesenchyme marker *Twist1* and subpopulation specific markers, *Hand2*, *Dlx2*, *Zic1* and *Alx1* from E9.5 mouse and E11.5 rat embryos. Both side view and front views are shown. Schematics summarizes the spatial expression pattern for genes in each subpopulation identified in Figure 4E. The name of each subpopulation is annotated next to the schematics.

Single-cell data from the three stages were integrated independently for each species and visualized in the UMAP space (**Fig. 4C**). Twenty-seven clusters were identified in each species and annotated based on literature-curated marker genes^61^ (**Fig. S6A, B**). These clusters corresponded to lineage-matched cell types across species (**Fig. 4C** and **Fig. S6A**). We next focused on clusters expressing key cranial mesenchyme transcription factors (TFs)^62^, including *Twist1*, *Prrx1*, *Msx1*, *Sox9*, and *Snai1/2*. These clusters were grouped and defined as cranial mesenchyme for subsequent analyses (**Fig. 4C** and shaded boxes in **Fig. S6B**).

To align developmental stages using transcriptomic profiles rather than relying solely on morphological correspondence, we performed principal component analysis (PCA) of pseudo-bulked cranial mesenchyme single-cell transcriptomes across all three profiled developmental stages of the two species and subsequently plotted each embryo in PC1–PC2 space (**Fig. 4D**). PC1 consistently separated the two species (mouse versus rat), while PC2 captured developmental progression within each species. Along the PC2 axis, E9.5 mouse embryos aligned most closely with the E11.5 rat embryos (**Fig. 4D**), which was consistent with their morphological similarity at these stages (**Fig. 4B**). Given the prevalence of cranial mesenchymal cells in E9.5 mouse embryos, together with the transcriptomic stage match between E9.5 mouse and E11.5 rat, we focused our subsequent analyses on comparing E9.5 mouse and E11.5 rat cranial mesenchyme populations.

### Cranial mesenchyme comprises four spatially distinct subpopulations conserved across mouse and rat

Cranial mesenchyme from both species segregated into several clusters, with four major clusters encompassing majority of mesenchymal cells in the head (**Fig. 4C**). Each of the four clusters expressed pan-mesenchymal TFs while exhibiting a distinct set of marker genes, many of which corresponded to previously described facial “positional identity” programs^63,64^ (**Fig. 4E** and **Table S1**). For example, Alx transcription factor family are primarily expressed in the frontonasal prominence (FNP)^63^, whereas Dlx TFs are predominantly expressed in the maxilla and mandible primordia^64^. We therefore hypothesized that the four mesenchymal clusters represent distinct spatial domains within the developing facial primordium.

To test this, we performed whole-mount in situ hybridization in E9.5 mouse and E11.5 rat embryos using probes for cluster-specific genes (**Fig. 4F** and **Fig. S7**). Indeed, these genes partitioned the facial primordium into four spatial domains defined by two orthogonal axes: an anterior–posterior axis separating FNP and first branchial arch (BA1), and a medial–lateral axis distinguishing midline-proximal from lateral facial regions (**Fig. 4F**). Specifically, the Hand2^+^/Pitx2^+^ domain localized to the median portion of the BA1, hereafter termed the posterior–medial (PM) domain, whereas the Dlx2/3/5^+^ domain was confined to the lateral BA1, designated posterior–lateral (PL). Within the FNP, the Alx1/3/4^+^ domain occupied a broader territory extending toward the periocular region, defined as anterior–lateral (AL), whereas the Zic1^+^/Lum^+^ domain was narrower and restricted to the middle of the FNP, designated anterior–medial (AM) (**Fig. 4F** and **Fig. S7A**). Moreover, pan-cranial mesenchyme TFs such as *Twist1*, *Sox9*, *Msx1*, *Tfap2a* and *Snai1/2* were broadly expressed throughout the facial primordium (**Fig. 4F** and **Fig. S7B)**. Together, these results demonstrate that in both mouse and rat, the early facial primordium is organized into spatially distinct mesenchymal domains with unique transcriptional signatures.

### Quantitative species biased gene expression within spatially matched facial domains

After establishing spatially matched domains between mouse and rat, we identified genes showing species-biased expression within each domain, defined as those differing in expression by more than 1.4 fold (log_2_FC> 0.5 and adjusted p-value <0.01; **Fig. S8A** and **Table S2**). Notably, TFs associated with mesenchymal lineage and/or positional identity comprised a substantial fraction of the species-biased genes in each domain (TFs highlighted in **Fig. S8A**). Interestingly, many TFs exhibiting divergent expression between mouse and rat have been linked to haploinsufficiency and/or normal-range human facial variation in GWAS^57^ (**Fig. S8B**). These findings suggest that quantitative differences in TF dosage may contribute to facial diversity across mammalian species.

### Rat-mouse chimeras as a system to parse cell intrinsic versus extrinsic regulation of cranial mesenchyme

We next examined gene expression within the chimeras. To do so, we generated both intraspecies and interspecies chimeras between mouse and rat, encompassing all four donor–host combinations (**Fig. 5A**). For r>m chimeras, both WT and PRS mouse embryos were used as hosts. We injected fluorescently labeled wild-type ESCs (EGFP for mouse ESC, tdTomato for rat ESC) into unlabeled host blastocysts (**Fig. 5A**). In this setting, the intraspecies chimeras (m>m and r>r) exhibited high donor chimerism, whereas the interspecies chimeras (r>m or m>r) showed relatively low donor contribution, with donor-derived cells distributed in a heterogeneous pattern as previously reported^22,25–27^ (**Fig. 5B**).

**Figure 5.**
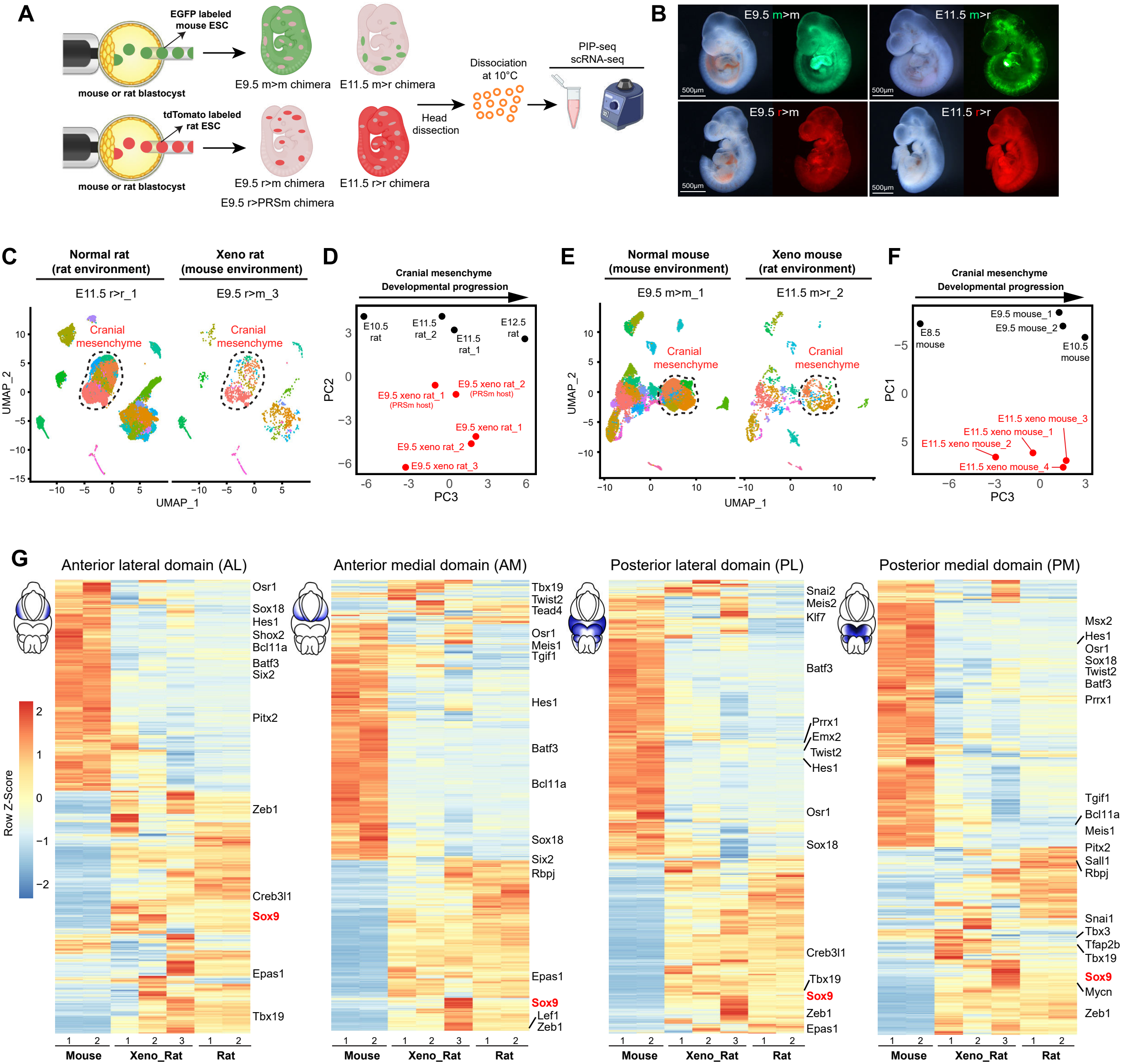
Species-biased gene expression patterns are broadly preserved in a xenogeneic developing environment of interspecies chimeras. **(A)** Schematic of experimental setup. Intra- and inter-species chimeras were generated by injecting fluorescent protein labelled ESCs into blastocysts in all four indicated combinations. For r>m chimeras, both WT and PRS mouse blastocysts were used as host embryos. Heads from stage matched chimeras were dissected and analyzed by single cell RNA-seq. **(B)** Representative brightfield and fluorescence images from four different types of chimeras at E9.5 (mouse host embryo) and E11.5 (rat host embryo). **(C)** Integrated scRNA-seq analysis of rat cells from intraspecies chimeras and interspecies chimeras. Representative separated UMAPs of two chimeras are shown. Cranial mesenchyme is highlighted. **(D)** PCA of gene expression for cranial mesenchyme, comparing xeno rat cells from E9.5 WT and PRS mouse hosts with rat embryos at different developmental stages. PC on the x-axis captures developmental progression and PC on the y-axis separates xenogeneic versus physiological developing environment. **(E)** Integrated scRNA-seq analysis of mouse cells from intraspecies chimeras and interspecies chimeras. **(F)** PCA of gene expression for cranial mesenchyme, comparing xeno mouse cells from E11.5 rat hosts with mouse embryos at different developmental stages. PC on the x-axis captures developmental progression and PC on the y-axis separates xenogeneic versus physiological developing environment. **(G)** Heatmaps showing expression of species-biased gene sets in four cranial mesenchyme populations defined in Figure 4E. Expression from seven different embryos are shown, each in a separate column. Three Xeno_Rat columns represent rat cells that were developed in the mouse embryos from r>m chimeras and collected at E9.5. Transcription factor genes are highlighted in black; *Sox9* is highlighted in red to demonstrate the consistent preservation of rat-biased gene expression pattern in xenogeneic mouse environment.

We performed single cell RNA-seq of whole heads from three r>m chimeras, two r>PRSm chimeras, four m>r chimeras, two m>m and four r>r chimeras. To assign species identity within interspecies chimeras, reads from each single cell were aligned to both mouse and rat reference genomes, and species origin was determined based on relative mapping efficiency (**Fig. S9A**). Chimerism estimated by scRNA-seq closely matched chimerism measured by flow cytometry from the same chimera, validating the species assignment strategy (**Fig. S9A**). Next, we integrated “xeno rat” cells (rat cells developed in mouse embryos) and “normal rat” cells (rat cells developed rat embryos) (**Fig. 5C** and **Fig. S9B, C**). Despite their low contribution to mouse embryo, xeno rat cells differentiated into all major cell lineages, including cranial mesenchyme, within the mouse host environment (**Fig. 5C** and **Fig. S9B, C**). Although donor chimerism across the four cranial mesenchyme domains was generally low and variable among individual chimeras, both r>PRSm chimeras exhibited preferential donor contribution to the posterior (PM and PL, future mandible) over the anterior (AM and AL) mesenchymal domains (**Fig. S9E**). This posterior contribution advantage was not observed in chimeras generated using WT mouse embryos as hosts (compare r>PRSm and r>m chimeras in **Fig. S9E**), suggesting that the mandible niche may already confer a competitive advantage to xenogeneic donor cells at E9.5. A parallel integration analysis was performed for “xeno mouse” cells and “normal mouse” cells, yielding concordant results (**Fig. 5E** and **Fig. S9D, F**).

Rat embryos exhibited an approximately two-day developmental delay relative to mouse embryos during mid-gestation (**Fig. 4B, D**). We therefore asked whether the host developmental environment alters the developmental tempo of donor cells in interspecies chimeras. To address this, we generated pseudo-bulk transcriptomic profiles of xeno rat cranial mesenchyme from E9.5 r>m and E9.5 r>PRSm chimeras and projected them into PCA space alongside normal rat cranial mesenchyme spanning three consecutive developmental stages (E10.5, E11.5, and E12.5) (**Fig. 5D**). Notably, PC2 distinguished cells by developmental environment (normal versus xenogeneic), whereas PC3 captured developmental progression (PC1 primarily reflected batch effects). All five E9.5 xeno rat cranial mesenchyme samples aligned most closely with E11.5 normal rat mesenchyme (**Fig. 5D**), indicating accelerated developmental progression of rat cells in the mouse host environment. Reciprocal analysis of m>r chimeras revealed the opposite trend: xeno mouse cells slowed their developmental progression in the rat host environment, with E11.5 xeno mouse cranial mesenchyme aligning most closely with E9.5 normal mouse mesenchyme (**Fig. 5F**). Taken together, these reciprocal analyses enabled developmental stage matching of cells from the same species across different host environments, thereby providing a foundation for subsequent investigation of how the host environment affects gene expression programs in donor cells.

### Species-specific programs associated with cranial mesenchyme lineage and positional identity are largely preserved in a xenogeneic environment

Having established species-specific gene expression differences in rat and mouse cranial mesenchyme, we next asked whether these differences were maintained in a xenogeneic developing environment, when the foreign donor cells were surrounded by the host cells. To address this, we compared the transcriptomes of E9.5 xeno rat cranial mesenchyme (from both WT and PRS mouse host) with those of E9.5 normal mouse and E11.5 normal rat cells within each spatially matched facial domain. Strikingly, xeno rat cranial mesenchyme transcriptomes more closely resembled normal rat cells, retaining the majority of rat-biased gene expression signatures across all four domains (**Fig. 5G** and **Fig. S10A**). In the reciprocal setting, xeno mouse cells similarly preserved mouse-biased gene expression programs (**Fig. S10B**). This widespread preservation of species-specific expression biases in a xenogeneic context encompassed many TFs associated with lineage and/or positional identity, including *Sox9* (highlighted in **Fig. 5G** and **Fig. S10A, B**). Together, these findings suggest that the maintenance of species-biased gene expression programs in a xenogeneic environment may underlie the preservation of donor species-specific shape in reconstituted mandibles.

### Donor cells alter housekeeping gene expression programs to adapt to the xenogeneic host environment

The remarkable adaptation of mandible size to the host species in both directions (“rat mini jaw” and “mouse mega jaw”) led us to hypothesize that donor cells should alter certain gene expression programs in xenogeneic environments to facilitate this adaptation. We therefore analyzed gene expression differences between xeno and normal cranial mesenchyme. Differential expression analysis comparing xeno rat cells (from both WT and PRS mouse hosts) with normal rat cells, and xeno mouse cells with normal mouse cells, identified large sets of upregulated and downregulated genes (**Fig. S13, A-C**). Gene Ontology (GO) analysis revealed that genes *up*regulated in xeno rat cells were enriched for pathways related to ribosome biogenesis, RNA processing, and cell cycle regulation (**Fig. 6A**). Strikingly, genes *down*regulated in xeno mouse cells were enriched for similar GO terms, as well as metabolic processes (**Fig. 6B**). These categories are considered to be associated with the so-called ‘housekeeping genes’, with functions in cell growth, cell proliferation and maintenance of basic cellular functions. The convergence of GO terms from xeno rat and xeno mouse cells suggests that adjustment of growth-associated housekeeping gene programs may be a broad feature of donor cells adapting to the xenogeneic host environment. Given that mouse embryos develop faster than rat embryos, the up- and down-regulation of houseeping genes in, respectively, xeno rat and xeno mouse cells, are consistent with the host-dependent adjustment of developmental tempo we observed (**Fig. 5D, F**).

**Figure 6.**
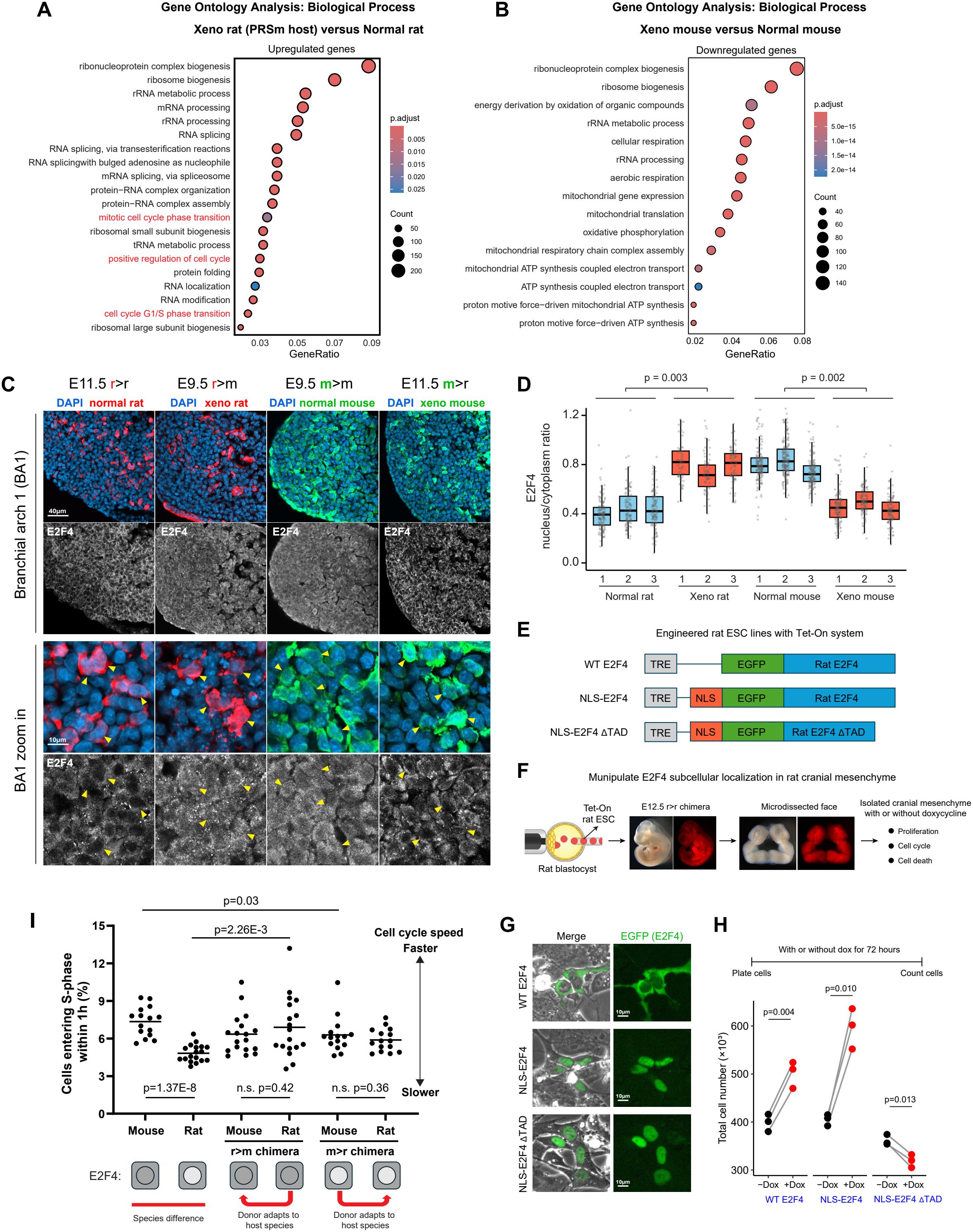
E2F4-mediated sensing and transcriptional adaptation of the cell growth programs in xenogeneic environment (A, **B)** Gene Ontology (GO) analysis of differentially expressed genes in rat (A) and mouse (B) cells developed in xenogeneic versus physiological environments. For rat cells, enriched GO terms associated with upregulated genes are shown. For mouse cells, enriched GO terms associated with downregulated genes are shown. The dot color reflects the adjusted p-value, and the dot size reflects the enriched gene counts in each GO category. GO terms related to the cell cycle are highlighted. **(C)** Transverse sections of the first branchial arch from intraspecies (E11.5 r>r, E9.5 m>m) and interspecies (E9.5 r>m, E11.5 m>r) chimeras. Tissues were stained for donor cells (tdT for donor rat cells and EGFP for donor mouse cells) and E2F4. Higher-magnification images are shown below. Arrowheads indicate donor cells. **(D)** Quantification of E2F4 nucleus/cytoplasm ratio in donor cells from chimeras. Three chimeras were analyzed for each condition. In the boxplot, the center line denotes the median, the box represents the interquartile range (25th–75th percentiles), and whiskers extend to the minimum and maximum values. Statistical significance was assessed using unpaired two tailed Welch’s t-test. **(E)** Generation of doxycycline inducible E2F4 variants with distinct subcellular localization and functional properties in rat ESCs. **(F)** Derivation of rat cranial mesenchyme through blastocyst injection of engineered rat ESCs for subsequent E2F4 functional assays. **(G)** Representative fluorescent images showing the subcellular localization of E2F4 variants in rat cranial mesenchyme following doxycycline induction. **(H)** Quantification of rat cranial mesenchyme cell numbers with or without doxycycline induction of the indicated E2F4 variants, assessing their effects on cell proliferation. Statistical significance was assessed using paired two tailed t-test. **(I)** Summary of S-phase entry speed of cranial mesenchyme from mouse, rat embryos, r>m chimeras and m>r chimeras. Each dot represents one embryo. The corresponding subcellular localization of E2F4 in each condition is illustrated schematically below. Statistical significance was assessed using unpaired two tailed Student’s t-test (bottom three p values) or unpaired two tailed Welch’s t-test (top two p values). n.s., not statistically significant.

### Targeted pathway analysis identified host environment dependent regulation of E2F4 subcellular localization

The remodeling of housekeeping gene expression programs in xenogeneic donor cells prompted us to investigate potential upstream regulators. Although our scRNA-seq data were informative, they provided an endpoint readout, posing challenges for identifying the upstream mechanisms driving these transcriptional changes. We therefore performed a targeted analysis of ten pathways known to regulate growth, proliferation, housekeeping gene expression, DNA damage and metabolic sensing, including mTOR, Hippo-YAP, DNA damage response, RB/E2F mediated cell cycle regulation, Hypoxia response, Apoptosis activation, cMYC mediated cell competition, P53 mediated stress response, and P16 mediated cell cycle arrest. We examined key protein marker readouts of these pathways by immunostaining mandibular arch tissues from intraspecies r>r and interspecies r>m chimeras (**Fig. S11, A-I**). Surprisingly, nine of the ten pathways examined showed no significant differences between normal rat and xeno rat cells (**Fig. S11J**).

In contrast, one marker E2F4, which is the most highly expressed E2F family member in cranial mesenchyme, displayed an interesting difference between normal and xeno rat cells. In normal rat cells from r>r chimeras, E2F4 was predominantly cytosolic, resembling its subcellular localization in surrounding host rat cells (**Fig. 6C**). Accordingly, E2F4 exhibited a low nuclear-to-cytoplasmic (N/C) ratio across independent chimeras (**Fig. 6D**). Strikingly, in xeno rat cells from r>m chimeras, E2F4 showed increased nuclear accumulation and adopted a localization pattern resembling that of surrounding host mouse cells (**Fig. 6C**). Consistently, the E2F4 N/C ratio was significantly increased in xeno rat cells compared with normal rat cells (**Fig. 6D**).

To test the generalizability of this observation, we performed the reciprocal analysis by comparing E2F4 subcellular localization in normal mouse cells from m>m chimeras with that in xeno mouse cells from m>r chimeras (**Fig. 6C**). Quantification indicated the E2F4 N/C ratio was significantly decreased in xeno mouse cells compared with normal mouse cells (**Fig. 6D**). Together, these data indicated that E2F4 subcellular localization in xenogeneic donor cells shifted toward the pattern characteristic of the host species. Indeed, mouse and rat exhibited distinct E2F4 N/C ratios as shown by staining results in the r>r and m>m chimeras (**Fig. 6C**). Given the low chimerism of xenogeneic donor cells in interspecies chimeras, these results suggest that E2F4 N/C ratio is regulated by the host embryonic environment. We further note that the xenogeneic environment sensing by E2F4 is not restricted to the cranial mesenchyme, as we also observed the altered N/C ratio in donor cells beyond the facial primordia (**Fig. S12, A-F**), suggesting it may represent a systemic and generalizable mechanism of adaptation to the host enviroment.

### Increase in nuclear E2F4 is sufficient to accelerate proliferation dynamics of rat cranial mesenchyme

The above results reveal that the nuclear abundance of E2F4 in xenogeneic donor cells differs from those seen under physiological conditions. We next sought out to test if the increase in E2F4 nuclear abundance is sufficient to produce measurable effects on cell proliferation, the main cellular process controlled by the E2F factors. To this end, we generated rat ESC lines expressing one of three different E2F4 variants under a doxycycline-inducible promoter: (i) EGFP-E2F4, which retains the endogenous subcellular localization of E2F4, (ii) NLS-EGFP-E2F4, in which E2F4 is constitutively targeted to the nucleus, and (iii) NLS-EGFP-E2F4-△TAD, in which the C-terminal pocket protein binding domain of E2F4 is deleted, disrupting transactivation function ^65,66^ (**Fig. 6E** and **Fig. S13D**). To obtain rat cranial mesenchyme carrying these constructs, we injected each rat ESC line into rat blastocysts, isolated donor-derived cranial mesenchyme from E12.5 r>r chimeras and subsequently performed functional assays to assess cell proliferation (**Fig. 6F**). Strikingly, induction of both WT E2F4 and NLS-E2F4 expression increased cell proliferation of cranial mesenchyme, with NLS-E2F4 exerting a greater effect, whereas induction of NLS-E2F4-△TAD conversely reduced proliferation, consistent with a dominant-negative effect (**Fig. 6G, H**). Cell cycle and cell death analysis indicated that increased nuclear E2F4 facilitated the G1 to S phase transition without inducing apoptosis (**Fig. S13H, I**). Interestingly, E2F4 also functions as a cell cycle activator in rat ESCs (**Fig. S13, E-G**). These results are surprising, considering that E2F4 has been primarily viewed as a ‘repressive E2F’ whose nuclear translocation oposses activating E2Fs to restrain cell proliferation^67–72^. In contrast, our data show that increased nuclear E2F4 is sufficient to boost cell proliferation rate in rat cranial mesenchyme and ESCs.

### Xenogeneic donor cells adjust cell cycle dynamics through E2F4’s cell cycle activator function

Given this surprising cell cycle activator role of E2F4 in cranial mesenchyme, we hypothesized that altered N/C ratios of E2F4 in the xenogeneic environments may be associated with the reciprocal adaptations of cell proliferation dynamics. To investigate this, we employed a pulse–chase labeling strategy^73^ to quantify cranial mesenchyme proliferation rates in mouse, rat, and interspecies chimeras. Pregnant dams were first injected with EdU, followed one hour later by BrdU. Embryos were harvested one hour after BrdU administration and subjected to flow cytometric analysis (**Fig. S13J**). We defined the cranial mesenchyme by gating on Cd45^-^ (hematopoietic), Ter119^-^ (erythroid), CD31^-^ (endothelial), Pdgfra⁺ (mesenchyme) population. Within the cranial mesenchyme, the percentage of BrdU⁺/EdU⁻ fraction (Q3) served as a proxy for S-phase entry rate (**Fig. S13, K-N**).

Rat cranial mesenchyme displayed a significantly reduced S-phase entry rate compared to mouse (**Fig. 6I**), indicating slower proliferation, in agreement with its lower E2F4 N/C ratio (**Fig. 6D**). We next examined cell cycle dynamics of xeno rat cells in r>m chimeras (**Fig. S13M**) and xeno mouse cells in m>r chimeras (**Fig. S13N**). Although xeno rat cells exhibited considerable inter-chimera variability, their mean S-phase entry rate closely matched that of host mouse cells and was higher than that of normal rat cells, demonstrating that donor rat cells adjusted their proliferation dynamics to match the host mesenchyme (**Fig. 6I**). Conversely, xeno mouse cells cycled slower than normal mouse cells while matching the proliferation dynamics of host rat cells. Notably, across these conditions, increased nuclear accumulation of E2F4 was associated with a higher S-phase entry rate, consistent with our functional data supporting a role for E2F4 as a cell cycle activator (**Fig. 6I**). Taken together, these observations suggest that in rat-mouse interspecies chimeras, host embryos establish a developmental environment that modulates donor cell proliferation by adjusting the nuclear abundance of E2F4 in donor cells (**Fig. 6I**).

## Discussion

Skeletal shape and size typically diverge in parallel, reflecting the highly polygenic genetic programs underlying these traits in naturally evolved species. Here, we leveraged mammalian interspecies chimera system to explore whether regulation of species-specific shape and size can be mechanistically uncoupled. By reducing *Sox9* gene dosage in the host embryo, we conferred donor cell advantage in the lower jaw primordium without ablation of the host progenitors, enabling the reconstitution of a rat mandible in a mouse host embryo (“rat mini jaw”) and a mouse mandible in a rat host embryo (“mouse mega jaw”). Interestingly, reconstituted jaw largely preserved donor shape in a chimerism-dependent manner, but adapted its size to the host species.

Transcriptomic comparisons of cranial mesenchyme from interspecies and intraspecies chimeras revealed strong preservation of donor species–specific programs governing lineage and positional identity, while housekeeping genes associated with cell cycle progression, RNA processing, and ribosome biogenesis underwent extensive remodeling in the xenogeneic developmental environment. These results suggest a model in which skeletal shape is governed predominantly by cell-intrinsic, genetically encoded developmental programs, whereas skeletal size is regulated by extrinsic cues from the host environment, likely through modulation of the housekeeping gene networks.

Our discovery of the xenogeneic environment sensing by E2F4 represents an important first step towards understanding mechanisms underlying transcriptional adaptations that ultimately alter the proliferation dynamics and developmental tempo of donor cells. This complex process likely involves many pathways and factors. Nonetheless, sufficiency of increased E2F4 nuclear abundance for boosting proliferation rates suggests that regulation of E2F4 nucleocytoplasmic shuttling may be a central mechanism by which growth-associated housekeeping gene expression programs and cell cycle speed adapt to the host. Identifying the upstream signals controlling E2F4 nuclear translocation remains an important direction for future investigation. In cultured intestinal epithelial cells, mitogenic stimuli, including serum and lysophosphatidic acid, promote E2F4 nuclear translocation through MEK/ERK activation and GSK3 inhibition^74,75^. Hypoxia has also been shown to promote the formation of nuclear E2F4-containing transcriptional complexes^76,77^. Thus, species specific differences in the availability of mitogenic signals or in physicochemical properties of the embryonic environment, such as oxygen tension, may contribute to the regulation of E2F4 subcellular localization and thereby tune cellular proliferation dynamics. Importantly, since the xenogeneic environment sensing by E2F4 is not restricted to the cranial mesenchyme, it may represent a systemic and generalizable mechanism of proliferation program adaptation in interspecies chimeras.

Our study reveals an unexpected role for E2F4 as a cell cycle activator. E2F4 has been canonically viewed as a repressor, whose nuclear translocation, dependent on the pocket proteins such as Rb, oposes function of activating E2Fs to restrict S-phase entry ^67–72,78^. In contrast, our data show that increased nuclear abundance of E2F4 can promote cell proliferation, in agreement with a previous study from mouse ESCs that reported an activating (and pocket protein-independent role) of E2F4 in cell proliferation^66^. Consistent with such possibility, E2F4 knockout mice exhibit reduced body size at both embryonic and adult stages^79,80^, further supporting a potential growth-promoting role for E2F4. Because much of the functional characterization of E2F4 has been performed in transformed cell lines, its physiological roles may warrant further investigation, especially in the context of environment sensing and species-specific adjustment of proliferation tempo.

We acknowledge that our data may seem counter-intuitive: on one hand we show that in a xenogeneic environment of the mouse embryo, rat cranial mesenchyme cells have higher nuclear level of E2F4, faster proliferation, and increased developmental tempo, and on the other hand, over the course of development they produce an organ that is smaller in size than the jaw grown in the rat embryo. The reverse is true for the mouse cells developing in the rat embryo. How can this discrepancy be explained? Organ size is determined by multiple factors, including rates of cell proliferation and death, individual cell size, and the duration of organogenesis^81–84^. The organ size adaptation observed in our interspecies chimeras likely reflects the combined effects of these parameters. One possible model based on our data is that xenogeneic donor cells adjust their cell cycle dynamics to match those of host cells, thereby maintaining a relatively stable number of cranial mesenchyme cells. Within the developmental timeframe defined by the host species (E18.5 for mouse hosts and E21.5 for rat hosts), the reconstituted mandibles reach a size similar to the host species. The contribution of later developmental processes, such as bone ossification, to mandible size adaptation remains to be investigated.

Our study introduces a new strategy to open an “organ niche” by tuning TF dosage without ablating host organ progenitors. Unlike canonical competitive niche models that reduce host cell proliferation^49^, *Sox9* heterozygosity in host embryos selectively favors donor contribution to mesenchymal condensates, conferring a differentiation advantage. We speculate that this TF dosage dependent organ niche may be broadly applicable, given that many transplantable organs, including the heart, lung, and kidney, rely on organ-specific TFs whose heterozygosity often results in maturation defects^85–91^. In interspecies chimeras, donor contribution is typically limited because of the mid-gestation xenogeneic barrier^26^, posing a major challenge for reconstructing organs whose size scales with progenitor number. By targeting a later stage of organ maturation, even a small pool of xenogeneic donor cells can expand over time and progressively outcompete host cells. Thus, manipulation of TF dosage in the host embryo represents a promising strategy to circumvent xenogeneic barrier.

## Acknowledgments

We dedicate this study to Nicole Le Douarin, whose pioneering interspecies chimera experiments in avian embryos inspired generations of neural crest researchers. We thank Jaaved Mohammed, Dori Dorombozi and Shota Homma for laboratory and administrative support; Toshiya Nishimura and Joydeep Bhadury for their advice on rat ESC derivation, culture and chimera work; Catherine Carswell-Crumpton and Cheng Pan for their advice on flow cytometric assays; Hannah Long and Laura Pisani for their advice on MicroCT imaging; Jordan Valgardson, Sahin Naqvi and Seungsoo Kim for their advice on comparative genomic analysis; We thank Alyssa Hirakata Chang, Jinyu Zhang, Sahin Naqvi, Seungsoo Kim, Daniel Dan Liu, Shiran Bar, Chunyang Ni, Emma Magee, Marko Dunjic, Dongwan Kim, Gabriel Lopez and Kenichiro Taniguchi for their critical reading of the manuscript. Stanford Stem Cell Institute FACS Core provided access to flow cytometers. Stanford Transgenic, Knockout and Tumor model Center provided assistance for preparing pseudo pregnant mice. Stanford Center for Innovation in *In vivo* Imaging (SCi^3^) provided access to MicroCT scanner. Stanford Cell Sciences Imaging Facility provided access to confocal microscope.

## Author contributions

Conceptualization: SW, HN, JW

Methodology: SW, LI, TC, JM, ST, TS, FPS

Formal analysis: SW, LI, JM, TS

Investigation: SW, LI, TC, JM, ST, TS, FPS, NH, RF, MK, CTC, HN, JW

Writing – original draft: SW, JW

Writing-review and editing: SW, HN, JW

Supervision: HN, JW

Funding acquisition: SW, HN, JW

## Data, code, and materials availability

All sequencing datasets have been deposited in NCBI GEO and are publicly available at accession GEO: GSE316653.

## Supplementary Materials

Materials and Methods

Figs. S1 to S13

Tables S1 to S5

Videos S1 to S5

**Table S1. Top 200 marker genes for each cluster in mouse and rat single-cell RNA-seq datasets.**

**Table S2. Species-biased genes identified from stage-matched mouse and rat cranial mesenchyme subpopulations.**

**Table S3. Differentially expressed genes in cranial mesenchyme developed in normal versus xenogeneic environments.**

**Table S4. Primary antibodies used for immunohistochemistry.**

**Table S5. Antibodies used for flow cytometry analysis.**

**Video S1. Morphological comparison of the left mandible between E18.5 B6 mouse and E21.5 Wistar rat embryos (4 views).**

**Video S2. Morphological comparison of the maxilla between E18.5 B6 mouse and E21.5 Wistar rat embryos (4 views).**

**Video S3. Morphological comparison of the left nasal bone between E18.5 B6 mouse and E21.5 Wistar rat embryos (4 views).**

**Video S4. Morphological comparison of the palatine bone between E18.5 B6 mouse and E21.5 Wistar rat embryos (4 views).**

**Video S5. Morphological comparison of the premaxilla between E18.5 B6 mouse and E21.5 Wistar rat embryos (4 views).**

## Materials and Methods

### Mouse and Rat models used in this study

C57BL/6J (RRID:IMSR_JAX:000664), B6 Wnt1-Cre2 (RRID:IMSR_JAX:022501), Sox9^flox^ (RRID:IMSR_JAX:013106) and ROSA-DTA (RRID:IMSR_JAX:009669) mice were obtained from The Jackson Laboratory. CD1(ICR) (Charles River:022) mice were obtained from Charles River Laboratories. Wistar rats (Charles River:003) were obtained from Charles River Laboratories.

### Embryonic stem cell culture

All mouse and rat embryonic stem cell (ESC) lines were maintained on mitomycin C–treated CF1 mouse embryonic fibroblast (MEF) feeder cells prepared in house. The SGE2 mouse ESC line was previously established and validated^24^. The EGFP labeled T1-3 rat iPSC line was previously established and validated^92^. The Wistar-tdt-rESC-5.1 rat ESC line was derived in this study.

Undifferentiated mouse ESCs (SGE2 line, XY) were cultured in DMEM (Gibco, 11960044) supplemented with 10% ESC-qualified fetal bovine serum (Sigma-Aldrich, ES009-M), 1,000 U/mL mouse leukemia inhibitory factor (LIF; Sigma-Aldrich, ESG1106), 1 μM PD0325901 (Selleckchem, S1036), and 3 μM CHIR99021 (Selleckchem, S2924). Undifferentiated rat ESCs (Wistar-tdt-rESC-5.1 line, XY) and rat iPSCs (T1-3 line, XY) were maintained in N2B27 basal medium supplemented with 1,000 U/mL rat LIF (Sigma-Aldrich, ESG2206), 1 μM PD0325901, and 3 μM CHIR99021.

### Derivation of rat ESC line

Wild-type Wistar female rats were mated with CAG-tdTomato transgenic Wistar male rats. Blastocysts were flushed from the uteri of time-pregnant females at embryonic day 4.5 (E4.5). The zona pellucida was removed by incubating blastocysts in acid Tyrode’s solution (CytoSpring, AT001). Each zona-free blastocyst was transferred to an individual well of a 12-well plate containing mitomycin C–treated CF1 MEF feeder cells plated at high density (5 × 10^5^ MEFs per well). The derivation medium was identical to the culture medium used for the Wistar-tdt-rESC-5.1 line. After 7 days, blastocysts exhibiting compact, round outgrowths were selected for single-cell dissociation. Dissociated cells were replated into new wells of a 12-well plate containing dense MEF feeders (5 × 10^5^ MEFs per well). Among the established lines, line 5.1 inherited the CAG-tdTomato transgene, exhibited an XY genotype, and was capable of generating high chimerism rat>rat chimeras. This line was used for all subsequent experiments.

### Genetic modification of rat ESCs

To investigate the functional consequences of altered E2F4 subcellular localization, we generated three rat ESC lines expressing distinct E2F4 variants under a doxycycline-inducible promoter: (i) EGFP-E2F4 (WT E2F4), (ii) NLS-EGFP-E2F4 (nuclear-targeted E2F4), and (iii) NLS-EGFP-E2F4-ΔTAD (nuclear-targeted E2F4 lacking the C-terminal transactivation domain). Each E2F4 variant was cloned downstream of a tetracycline-responsive element (TRE) promoter in a bicistronic piggyBac plasmid. A Ubc promoter-driven NeoR selection cassette within the piggyBac construct enabled the selection of cells with stable transgene integration. Rat ESCs were cultured in 6-well plate before transfection. 1.5μg piggyBac plasmid and 0.5μg helper plasmid (pCAG-transposase) were transfected into rat ESCs with Lipofectamine 3000 (Life Technologies, L3000-015) following vendor’s recommended protocol. Cells with stable transgene integration were enriched by culturing in medium supplemented with G418 (200μg/mL, Invivogen, ant-gn-1) for 10 days.

### Mouse embryo collection and culture

Three- to four-week-old CD1 female mice were superovulated by intraperitoneal injection of 7.5 U pregnant mare serum gonadotropin (PMSG; Lee BioSolutions, 493-10-10). Forty-eight hours later, 7.5 U human chorionic gonadotropin (hCG; Sigma-Aldrich, CG10-1VL) was administered, and females were immediately paired with CD1 stud males. For mice on a C57BL/6 genetic background (Wnt1-Cre2^Tg/+^, Sox9 ^flox/flox^, R26^DTA/DTA^), 5 U PMSG and 5 U hCG were used. Females with a vaginal plug were identified the following morning, and noon was designated as embryonic day 0.5 (E0.5). Morula-stage embryos were flushed from the oviducts and proximal uterine horns at E2.5. Morulae were cultured overnight in KSOM-AA medium (Sigma-Aldrich, MR-106-D) to allow development to the blastocyst stage. Blastocysts with well-expanded cavities were selected for microinjection.

### Rat embryo collection and culture

Seven- to ten-week-old Wistar female rats were synchronized for estrous cycle by intraperitoneal injection of 40 μg luteinizing hormone–releasing hormone (LH-RH; Sigma-Aldrich, L4513). 96 hours later, females were paired with Wistar stud males. Females with a vaginal plug were identified the following morning, and noon was designated as embryonic day 0.5 (E0.5). Blastocysts were flushed from the uteri at E4.5 and cultured in Rat KSOM medium (Cosmo Bio, ARK-R-R151) for 2–4 h. Blastocysts with well-expanded cavities were selected for microinjection.

### Genome editing of rat embryos by Cas9/sgRNA ribonucleoprotein (RNP) electroporation

Wistar female rats were administered with LH-RH and mated with stud males as mentioned above. Zygotes were collected from the swollen ampulla of the female rats at E0.5. Cumulus cells were removed by incubating the cumulus-oocyte complex in the M2 embryo media (CytoSpring, M2103) containing 0.3 mg/ml hyaluronidase (Sigma-Aldrich, H4272). The cumulus cell free zygotes were cultured in Rat KSOM medium (Cosmo Bio, ARK-R-R151) in a hypoxia incubator (37℃, 5% O2) for 2-4 hours before electroporation. Before electroporation, the zygotes were washed three times in M2 medium. 20-30 zygotes were transferred into the small space between two electrodes of the BEX CFB16-HB electroporator (BEX CO.,LTD). The space between electrodes was pre-filled with 5uL Opti-MEM medium (Gibco, 31985062) containing 20ng/μL S.p. HiFi Cas9 Nuclease V3 protein (Integrated DNA Technologies, 1081061) and 20ng/μL sgRNA targeting rat Sox9 (Synthego, 5’-gtgtcggagcctgagcccga - 3’). This low RNP concentration reduced genome editing efficiency, thereby enabling the generation of Sox9 heterozygous knockout rat embryos. The electroporation program for Wistar zygotes was: DC V: 25 V, 3ms ON, 100 ms OFF, Pd Alt 4 cycles. Following electroporation, zygotes were washed three times in M2 medium and cultured in Rat KSOM medium for 5 days in a hypoxic incubator, with daily medium change. We found that both hypoxic culture condition and daily medium change facilitated the development of rat embryos to the blastocyst stage *in vitro*. 5 days after culture, embryos that developed into blastocyst stage were selected for either direct embryo transfer or microinjection.

### Chimera generation by embryo manipulation

All intraspecies and interspecies chimeras were generated by injection of embryonic stem cells (ESCs) into blastocyst-stage embryos. A laser-based micromanipulation system (RI Saturn 5 Active™ laser system; CooperSurgical) was used to perforate the zona pellucida and trophectoderm. Individual ESCs were then injected into the blastocoel cavity and positioned adjacent to the inner cell mass. Detailed procedures for each chimera condition are described below.

To generate m>m or r>m chimeras, mouse or rat ESCs were dissociated into single cells using TrypLE Express enzyme (Thermo Fisher Scientific, 12604021) and resuspended in the corresponding ESC culture medium. For each mouse blastocyst, 6–8 mouse ESCs or 5–6 rat ESCs were injected. Following injection, chimeric embryos were cultured in KSOM-AA medium for 1–2 h to allow recovery. Chimeric mouse blastocysts were then transferred into the uteri of pseudopregnant CD1 female mice at 2.5 days post coitum.

To generate r>r or m>r chimeras, rat or mouse ESCs were dissociated into single cells using TrypLE Express enzyme and resuspended in the corresponding ESC culture medium. For each rat blastocyst, 8–10 rat ESCs or 6–8 mouse ESCs were injected. Following injection, chimeric embryos were cultured in Rat KSOM medium for 1–2 h to allow recovery. Recovered rat blastocysts were transferred into the uteri of pseudopregnant Wistar female rats at 3.5 days post coitum.

### Immunohistochemistry and microscopy

r>m chimeras (E9.5, E11.5, E18.5), r>r chimeras (E11.5), m>m chimeras (E9.5, E11.5, E18.5) and m>r chimeras (E11.5, E21.5) were fixed in 4% paraformaldehyde (Santa Cruz Biotechnology, SC-281692) at 4 °C overnight. Fixed tissues were washed three times with PBS and cryoprotected in 30% sucrose at 4 °C overnight. Samples were embedded in Tissue Plus O.C.T. compound (Fisher Scientific, 23-730-571) and sectioned at 15 μm using a cryostat. For immunostaining, frozen sections were thawed to room temperature and rehydrated in PBS. Sections were permeabilized and blocked for 1 h at room temperature in PBS containing 5% normal donkey serum (SouthernBiotech, 0030-01) and 0.5% Triton X-100 (Sigma-Aldrich, T9284). Primary antibodies diluted in blocking buffer were applied to sections and incubated overnight at 4 °C. Slides were washed three times with PBS and incubated with appropriate secondary antibodies and DAPI (1 μg/mL; Thermo Fisher Scientific, 62248) in blocking buffer for 1 h at room temperature. After three additional washes with PBS, sections were mounted using Fluoromount-G (SouthernBiotech, 0100-01). Images were acquired using a Keyence BZ-X710 All-in-One fluorescence microscope or an LSM 980 confocal microscope. Primary antibodies and dilution ratios are listed in **Table S4**.

### Single-cell RNA sequencing by PIP-seq

For E8.5, E9.5, E10.5 mouse embryos, E10.5, E11.5, E12.5 rat embryos shown in Fig. 4A, and all chimera conditions shown in Fig. 5A, a cold-digestion protocol^93^ was used to maximize cell viability during single-cell dissociation. Embryos were dissected in ice-cold Hank’s balanced salt solution (HBSS; Sigma-Aldrich, 55037C-1000ML). Single-cell suspensions were generated using a papain-based Neural Tissue Dissociation Kit (Miltenyi Biotec, 130-092-628), with all incubation steps performed at 4 °C. Each embryo was incubated in 500 μL Mix 1 for 15 min at 4 °C, followed by addition of Mix 2 and further incubation for 20 min at 4 °C. During digestion, embryos were gently triturated using a P1000 pipette every 10 min until fully dissociated. The resulting cell suspensions were filtered through a 100 μm cell strainer and centrifuged at 500 × g for 5 min at 4 °C. Supernatants were removed, and cell pellets were subjected to ammonium–chloride–potassium (ACK) lysis (Thermo Fisher Scientific, A1049201) to remove red blood cells. Following ACK lysis, cells were washed twice with 2 mL FACS buffer (PBS supplemented with 2% fetal bovine serum and 0.1% Pluronic F-68), with centrifugation at 500 × g for 5 min at 4 °C after each wash. After the final wash, cells were resuspended in FACS buffer and adjusted to a concentration of 4,000 cells/μL. For each sample, 40,000 cells were processed according to the PIP-seq T20 3′ Single Cell RNA Kit protocol (FBS-SCR-T20-4-V4.05; Fluent Biosciences). Libraries were prepared using reagents provided in the kit and sequenced on an Illumina NovaSeq X Plus instrument (PE150).

### Whole mount *in situ* hybridization

cDNA templates for mouse and rat genes used in *in situ* hybridization experiments were synthesized by Twist Bioscience. All antisense RNA probes were generated in house and labeled with digoxigenin. Briefly, 200 ng of cDNA template was combined with 2 μL 10x transcription buffer, 2 μL 10x DIG labeling mix, 2 μL T7 RNA polymerase, and nuclease-free water to a final volume of 20 μL. In vitro transcription was performed for 2 h at 37 °C. The reaction was terminated by incubation with 1 μL TURBO DNase I for 15 min at 37 °C. Synthesized RNA probes were precipitated with LiCl overnight at −20 °C. RNA pellets were resuspended in 40 μL TE buffer (10 mM Tris-HCl, 1 mM EDTA) and stored as 5 μL aliquots at −80 °C.

In situ hybridization was performed as previously described^94^. E9.5 mouse embryos and E11.5 rat embryos were dissected in ice-cold PBS and fixed overnight in 4% PFA at 4 °C. Embryos were dehydrated through a graded ethanol–PBST series (PBS containing 0.1% Tween-20) and stored at −20 °C in 100% ethanol until use. For hybridization, embryos were rehydrated through a graded ethanol–PBST series, followed by 3 washes in PBST. Samples were bleached in 1% hydrogen peroxide in PBST for 1 h, treated with proteinase K (10 μg/mL) for 25 min at 37 °C, washed once in 2 mg/mL glycine in PBST, and then washed twice in PBST. Embryos were refixed in 4% paraformaldehyde and 0.2% glutaraldehyde in PBST for 20 min at room temperature, followed by 2 washes in PBST. Embryos were then incubated in prehybridization solution for 1 h at 70 °C, followed by overnight hybridization with probes in hybridization solution at 70 °C. The following day, embryos were washed twice for 30 min each in solution 1 (50% formamide, 4× SSC, 1% SDS) at 70 °C, followed by 3x 5min washes in solution 2 (500 mM NaCl, 10 mM Tris-HCl, pH 7.5, 0.1% Tween-20) at room temperature. Embryos were incubated with RNase A (100 μg/mL) in solution 2 for 1 h at 37 °C, followed by one wash in solution 2 at room temperature. Embryos were then washed twice for 30 min each in solution 3 (50% formamide, 2× SSC) at 65 °C. Finally, embryos were washed 3 times for 5 min each in MABTL solution (100 mM maleic acid, pH 7.5, 150 mM NaCl, 0.1% Tween-20, 0.5 mg/mL levamisole). Subsequently, embryos were blocked in blocking solution (10% sheep serum and 2% Boehringer Mannheim Blocking Reagent in MABTL) for 3 h at room temperature. Following blocking, embryos were incubated with anti-digoxigenin–alkaline phosphatase (AP) conjugated antibody (Roche) diluted 1:4,000 in blocking solution overnight at 4 °C with gentle rocking. The following day, embryos were washed extensively in MABTL buffer with 10 washes of 1 h each at room temperature and then incubated in MABTL overnight. The following day, embryos were washed 3 times for 10 min each in NTMTL buffer (100 mM NaCl, 100 mM Tris-HCl, pH 9.5, 50 mM MgCl₂, 0.1% Tween-20, 0.5 mg/mL levamisole) at room temperature. Colorimetric detection was performed using BM Purple Chromogenic Reagent (Roche) for 2 h at room temperature. After 2 hours, embryos were washed 3 times for 5 min each in PBST and post-fixed overnight at 4 °C in 4% PFA /0.1% glutaraldehyde. Lastly, embryos were washed 2 times in PBST and stored in 80% glycerol/PBST for imaging. At least three embryos were imaged for each gene of interest.

### Whole mount skeletal staining

E18.5 mouse and E21.5 rat embryos were dissected in ice-old PBS and the skin and viscera were removed followed by dehydration in 95% ethanol overnight at 4°C. The next day the embryos were incubated with stain base solution (70% ethanol, 5% acetic acid) for 30 min, and then stained in 70% ethanol, 5% acetic acid, 0.02% alcian blue (diluted from 0.4% Alcian 8GX (Sigma-Aldrich, A-3157) in 70% ethanol solution), 0.05% alizarin red (diluted from 0.5% Alizarin Red S (Sigma-Aldrich, A5533) in instilled water stock solution) overnight rocking at room temperature. Following staining, embryos were incubated in stain base solution for 30 min, rinsed in water, incubated in 2% potassium hydroxide (KOH) solution rocking at room temperature overnight, and cleared in a 0.25% KOH-glycerol series (20% glycerol/0.25% KOH for 1 hour, 33% glycerol/0.25% KOH for 1 hour, 50% glycerol/0.25% KOH for 1 hour). The staining embryos were stored in 50% glycerol at room temperature. Images of the stained skeletons were taken using Leica M165 FC stereo microscope.

### Flow cytometry analysis of PBMC chimerism from m>m chimeras

For PBMC analysis, mice were anesthetized and blood samples taken via retroorbital bleeds. Red blood cells were lysed using ammonium chloride solution. Peripheral blood was then stained for using the following antibodies: BV421 anti-mouse CD45.2 (clone 104, BD Biosciences, 562895). Cells were re-suspended in PBS with propidium iodide (Sigma-Aldrich, P4864) at a concentration of 1 μg/mL. Cells were then analyzed for GFP expression by flow cytometry.

### MicroCT analysis of pre-neonatal facial skeletons in mouse, rat, and chimeras

Mouse embryos (C57BL/6 and CD1) were collected at E18.5, and rat embryos were collected at E21.5. m>m and r>m chimeras were collected at E18.5 and staged based on the host mouse embryos. m>r chimeras were collected at E21.5 and staged based on host rat embryos. All samples were fixed in 4% paraformaldehyde at 4 °C for 15 days prior to imaging. Embryos were imaged using a Bruker Skyscan 1276 microCT system with the following fixed parameters: 15 μm pixel size, 2K resolution, and a 0.25 mm aluminum filter. Images were acquired every 0.5° over a 360° rotation with two-frame averaging.

Bruker NRecon software was used for 3D reconstruction using the following settings: smoothing = 2, ring artifacts correction = 20, beam hardening = 0%, Gaussian Smoothening Kernel. Volume-of-interest (VOI) were cropped for the head region of each animal using Bruker DataViewer software. VOI of each animal was imported into Amira 3D 2021.1 software for bone segmentation. The mandible, maxilla, premaxilla, palatine, and nasal bones were segmented and pseudocolored using a consistent color scheme across mouse and rat embryos. Landmark sets defined by Ho et al.^95^ were applied to all bones in mouse embryos. An equivalent number of corresponding landmarks were extrapolated to rat facial bones to enable side-by-side comparative analysis. The surfaces of all segmented bones were exported as Wavefront obj format, and corresponding landmarks were exported as tab-delimited text files for downstream morphometric analysis in MeshMonk.

### Genotyping of chimeras

For the experiments shown in Fig. 1 and Fig. 2, m>m or r>m chimeras were generated using host mouse embryos derived from crosses between Wnt1-Cre2 ^Tg/+^ and Sox9 ^flox/flox^ mice. Host embryos were therefore either Wnt1-Cre2 ^Tg/+^, Sox9 ^flox/+^ (PRS embryos) or Sox9 ^flox/+^. To distinguish between these two host genotypes, droplet digital PCR (ddPCR) was performed to detect the presence or absence of Cre DNA in genomic DNA isolated from chimeric tissues.

Briefly, tail tips from individual m>m or r>m chimera were lysed in tissue lysis buffer (15mM Tris, 100mM NaCl, 5mM EDTA, 0.1% SDS, pH 8.4) supplemented with 200ug/mL proteinase K. Samples were incubated at 56 °C for 2 h, followed by heat inactivation of proteinase K at 75 °C for 30 min. Crude lysates were homogenized by vigorous pipetting and centrifuged at 3,000 × g for 5 min. The resulting supernatant containing genomic DNA was used directly for ddPCR analysis. ddPCR primers and probes were designed to target either Cre (forward, Cre-F/1, 0.9 uM TTGGCAGAACGAAAACGCTG; reverse, Cre-R/1, 0.9 uM, GGAAATCCATCGCTCGACCA; probe, Cre-P/1, 0.25 uM, [FAM]-CCGCAGGTGTAGAGAAGGCACT-ZEN/IBQ) or mouse P53 (forward, mP53-F/1, 0.9 uM GTGCTCACCCTGGCTAAAGT; reverse, mP53-R/1, 0.9 uM, AGGAGGATGAGGGCCTGAAT; probe, mP53-P/1, 0.25 uM, [HEX]-TGGGACCATCCTGGCTGTAGGT-ZEN/IBQ). The primers/probes and extracted DNA were mixed in a combined ddPCR reaction and run in standard conditions as described below. Each ddPCR reaction was prepared and analyzed with the QX200 ddPCR system (BioRad, Hercules, CA) in accordance with BioRad’s standard recommendations for use with their ddPCR Supermix for Probes (No dUTP) unless otherwise stated. All reactions had a final volume of 20 ul loaded into the droplet generator, each containing 1 ul of crude lysate. Thermocycler conditions: 95 °C x 10 minutes; 50 cycles of 94 °C x 30 sec and 60 °C x 60 sec; 98 °C x 10 minutes; hold at 4°C.

For the experiments shown in Fig. 3, m>r chimeras were generated using either WT rat embryos or rat embryos subjected to genome editing targeting Sox9. Tail tips from individual m>r chimeras were dissociated into single cells using a collagenase based dissociation buffer. For each chimera, 20,000 host derived rat tail tip fibroblasts were sorted and lysed in tissue lysis buffer (15 mM Tris, 100 mM NaCl, 5 mM EDTA, 0.1% SDS, pH 8.4) supplemented with 5% proteinase K. The crude lysates were used as templates for PCR amplification of a 567bp region of the rat Sox9 locus using the following primers: Geno_rat_Sox9_Fw1, 5′-agccctggtttcgttctctg-3′; Geno_rat_Sox9_Rv1, 5′-gtgtggcttgttcttgctgg-3′. The resulting PCR amplicons were purified and subjected to Sanger sequencing to determine the Sox9 genotype of each host rat embryo.

### Digital droplet PCR (ddPCR) assay for organ chimerism analysis

For r>m chimeras dissected at E18.5 and m>r chimeras dissected at E21.5, tail tips from individual embryos were lysed as described in the “Genotyping of chimeras” section. The resulting genomic DNA was used for ddPCR analysis to quantify tail-tip chimerism. ddPCR primers and probes were designed to target either mouse P53 (forward, mP53-F/1, 0.9 uM GTGCTCACCCTGGCTAAAGT; reverse, mP53-R/1, 0.9 uM, AGGAGGATGAGGGCCTGAAT; probe, mP53-P/1, 0.25 uM, [HEX]-TGGGACCATCCTGGCTGTAGGT-ZEN/IBQ) or rat P53 (forward, rP53-F/1, 0.9 uM GGCAGGACAAAGAAGGTGGA; reverse, rP53-R/1, 0.9 uM, GGGCAGTGCTATGGAAGGAG; probe, rP53-P/1, 0.25 uM, [FAM]-CGCCCTTCAGCTTCACCCCA-ZEN/IBQ). The primers/probes and extracted DNA were mixed in a combined ddPCR reaction and run in standard conditions. Percent chimerism was measured as donor species’ copies/μL divided by the sum of mouse and rat copies/μL.

For m>m chimeras collected at E18.5, individual organs were dissected from each chimera and lysed in a similar lysis buffer supplemented with 1mg/mL proteinase K. The left and right mandibles from each chimera were pooled prior to lysis to determine the overall level of mandible chimerism. Samples were incubated at 56 °C for 8 h with vigorous pipetting every 2 h to ensure complete homogenization, followed by heat inactivation at 75 °C for 30 min. Crude lysates were then chilled and centrifuged at 3,000 × g for 5 min. The resulting supernatants containing genomic DNA were used for ddPCR analysis. Donor SGE2 mouse ESCs carried a defined copy number of the CAG–EGFP transgene (2 copies as determined by ddPCR) in their genome, whereas host mouse embryos lacked both the CAG promoter and EGFP. In contrast, both donor and host mouse cells contained two copies of the endogenous mouse Trp53 locus, which was detected by ddPCR primers and probes as described above. Accordingly, the ratio of CAG–EGFP copy number/μL to mouse P53 copy number/μL was used as a proxy for the percentage of donor cell chimerism. ddPCR primers and probes were designed to target either CAG (forward, CAG-F/1, 0.9 uM CGGGGTTCGGCTTCTGG; reverse, CAG-R/1, 0.9 uM, GAAGGCATGAACATGGTTAGCA; probe, CAG-P/1.1, 0.25 uM, [FAM]-TGTGACCGGCGGCTCTA-ZEN/IBQ), EGFP (forward, EGFP-F/4, 0.9 uM ATGGCCGACAAGCAGAAGAA; reverse, EGFP-R/4, 0.9 uM, TGTTCTGCTGGTAGTGGTCG; probe, EGFP-P/4, 0.25 uM, [FAM]-AACATCGAGGACGGCAGCGT-ZEN/IBQ) or mouse P53 (forward, mP53-F/1, 0.9 uM GTGCTCACCCTGGCTAAAGT; reverse, mP53-R/1, 0.9 uM, AGGAGGATGAGGGCCTGAAT; probe, mP53-P/1, 0.25 uM, [HEX]-TGGGACCATCCTGGCTGTAGGT-ZEN/IBQ). The primers/probes and extracted DNA were mixed in a combined ddPCR reaction and run in standard conditions. Percent chimerism was measured as CAG-EGFP copies/μL divided by mouse P53 copies/μL.

### Mandible chimerism analysis for interspecies chimeras

To assess the spatial distribution of donor cell contribution within the mandible and its adjacent tissues, transverse sections of embryonic heads from six E18.5 r>PRSm chimeras and three E21.5 m>Sox9^+/−^ r chimeras exhibiting phenotypic rescue were analyzed. For each chimera, three transverse sections at distinct positions along the anterior–posterior axis were selected to sample different anatomical planes of the mandible. Twelve regions of interest (ROI) were selected from each tissue section, encompassing the mandible and its surrounding tissues, as schematically illustrated in Figs. 2E and 3E. Donor-derived cells were identified based on tdTomato (rat donor cells) or EGFP (mouse donor cells) fluorescence, with DAPI counterstaining marking the nuclei of both donor and host cells. Donor chimerism was quantified independently for each ROI, yielding 36 regional chimerism measurements per chimera.

### Flow cytometry analysis of apoptosis by Annexin-V staining in m>m chimeras

Facial tissue was micro-dissected from individual E10.5 m>m chimeras and dissociated into single cells by incubation in TrypLE Express enzyme (Thermo Fisher Scientific, 12604021) for 15 min at 37 °C, followed by gentle manual trituration. Single-cell suspensions were diluted in FACS buffer, filtered through a 100 μm cell strainer (Fisher Scientific, 07-201-432), and pelleted by centrifugation at 500g for 5 minutes. Cell pellets were resuspended in FACS buffer containing the following antibodies: PE/Cyanine5 anti-mouse CD45 antibody (clone 30-F11, BioLegend, 103109), APC/Cyanine7 anti-mouse CD31 antibody (clone 390, BioLegend, 102439), and PE anti-mouse CD140a (PDGFRα) antibody (clone APA5, BioLegend, 135905). Cells were incubated with the indicated antibodies for 30 min on ice, followed by one wash with FACS buffer and two washes with cold Annexin V Binding Buffer (BioLegend, 422201). Cells were then resuspended in 100 μL Annexin V Binding Buffer, and 5 μL Alexa Fluor 647–conjugated Annexin V (BioLegend, 640911) was added to each sample. Samples were incubated for 15 min at room temperature (25 °C) in the dark. Following incubation, 400 μL Annexin V Binding Buffer was added to each sample, and cells were pelleted by centrifugation. Cell pellets were then resuspended in Annexin V Binding Buffer containing DAPI (1ug/mL) to exclude dead cells and analyzed immediately by flow cytometry. Facial mesenchyme was defined as the CD45⁻ CD31⁻ PDGFRα⁺ population. Donor and host mesenchymal cells were distinguished based on the presence (donor) or absence (host) of EGFP signal. The percentage of Annexin V⁺ DAPI⁻ cells within the donor and host mesenchymal populations was quantified and compared. All antibodies used for flow cytometry experiments are listed in **Table S5**.

### Functional characterization of E2F4 in cell proliferation, cell cycle progression and apoptosis *in vitro*

To investigate the functional consequences of altered E2F4 subcellular localization, we generated three rat ESC lines expressing distinct E2F4 variants under a doxycycline-inducible promoter: (i) EGFP-E2F4 (WT E2F4), (ii) NLS-EGFP-E2F4 (nuclear-targeted E2F4), and (iii) NLS-EGFP-E2F4-ΔTAD (nuclear-targeted E2F4 lacking the C-terminal transactivation domain). Functional assays were performed in both rat ESCs and primary rat cranial mesenchyme cells.

For rat ESCs, single cells were plated at a density of 10,000 cells/cm^2^ on MEF feeder layers and cultured in the presence or absence of doxycycline (200 ng/mL) for 72 hours, followed by analyses of cell proliferation, cell cycle distribution and apoptosis rate. Cell proliferation was assessed by quantifying the total number of viable cells. For cell cycle analysis, ESCs were pulse-labeled with EdU for 30 minutes, fixed and processed using the Click-iT™ Plus EdU Alexa Fluor™ 647 Flow Cytometry Assay Kit (Thermo Scientific, C10634) according to the manufacturer’s instructions. DAPI (1 μg/mL) was added to quantify DNA content at the single-cell level. Cell cycle distribution was determined by flow cytometric analysis of EdU incorporation and DNA content. Apoptosis was assessed by Annexin-V staining as described above.

To obtain rat cranial mesenchyme cells carrying the corresponding inducible constructs, each engineered tdTomato^+^ rat ESC line was injected into rat blastocysts to generate r>r chimeras. Donor-derived cranial mesenchyme cells (CD45^-^, CD31^-^, PDGFRα^+^, tdTomato^+^) were isolated from E12.5 chimeric embryos by FACS and subsequently cultured in vitro for functional assays. Passage 1 rat cranial mesenchyme cells were seeded at a density of 40,000 cells/cm² on fibronectin (MilliporeSigma, FC010) coated plates and cultured in the presence or absence of doxycycline (200 ng/mL) for 72 hours. Cell proliferation, cell cycle distribution and apoptosis were assessed using the same procedures as described for rat ESCs.

### EdU, BrdU pulse chase labeling of facial mesenchyme *in vivo*

We adopted a protocol previously described by Heike et al.^73^ with minor modifications. For the four conditions shown in Fig. 6I, E10.5 mouse embryos and E10.5 r>m chimeras were developed in CD1 mouse surrogate mothers, whereas E12.5 rat embryos and E12.5 m>r chimeras were developed in Wistar rat surrogate mothers. Pregnant mice or rats were first injected intraperitoneally with EdU (1 mg EdU per 35 g body weight), followed by BrdU (2 mg BrdU per 35 g body weight) 1 h later. One hour after BrdU administration, pregnant females were sacrificed, and embryos or chimeras were dissected in ice-PBS. Face tissues were micro-dissected from individual embryos or chimeras and dissociated into single cells by incubation in TrypLE Express enzyme (Thermo Fisher Scientific, 12604021) for 15 min at 37 °C, followed by gentle manual trituration. Single-cell suspensions were diluted in FACS buffer, filtered through a 100 μm cell strainer (Fisher Scientific, 07-201-432), and pelleted by centrifugation at 500g for 5 min. Cell pellets were resuspended in blocking buffer (FACS buffer supplemented with 5% normal donkey serum and 1% BSA) and incubated on ice for 1 h. After blocking, cells were pelleted by centrifugation at 500 × g for 5 min, and the pellets were processed differently for the conditions described below. All antibodies used for flow cytometry experiments are listed in **Table S5**.

For mouse embryos, the cell pellets were resuspended in FACS buffer containing the following antibodies: PE/Cyanine5 anti-mouse CD45 antibody (clone 30-F11, BioLegend, 103109), PE/Cyanine5 TER-119 antibody (clone TER-119, eBioscience, 15-5921-81), APC/Cyanine7 anti-mouse CD31 antibody (clone 390, BioLegend, 102439), and PE anti-mouse CD140a (PDGFRα) antibody (clone APA5, BioLegend, 135905). Cells were incubated with the indicated antibodies for 30 min on ice, followed by one wash with FACS buffer. After washing, cells were pelleted by centrifugation and processed for fixation and permeabilization. EdU detection was performed according to the manufacturer’s instructions using the Click-iT Plus EdU Alexa Fluor 647 Flow Cytometry Assay Kit (Thermo Fisher Scientific, C10634). Following EdU staining, BrdU staining was performed according to the manufacturer’s instructions using the FITC BrdU Flow Kit (BD Biosciences, 559619). BrdU incorporation was detected using the FITC-conjugated anti-BrdU antibody (clone 3D4) provided in the kit. DNA content was analyzed by staining cells with DAPI.

For rat embryos, cell pellets were resuspended in blocking buffer containing goat anti–PDGFRα antibody (2 μg/mL; R&D Systems, AF1062) and incubated on ice for 30 min. Following primary antibody incubation, cells were washed once with FACS buffer and pelleted by centrifugation. Cell pellets were then resuspended in blocking buffer containing the following antibodies: PE anti-rat CD45 antibody (clone OX-1, BioLegend, 202207), PE anti-rat erythroid cells antibody (clone OX-83, BioLegend, 250403), BV605 anti-rat CD31 antibody (clone TLD-3A12, BD Biosciences, 744359), and Brilliant Violet 421™ AffiniPure® Donkey Anti-Goat IgG (H+L) antibody (Jackson ImmunoResearch, 705-675-147). Cells were incubated with the indicated antibodies for 30 min on ice, followed by one wash with FACS buffer. After washing, cells were pelleted by centrifugation and processed for fixation and permeabilization. EdU detection was performed according to the manufacturer’s instructions using the Click-iT Plus EdU Alexa Fluor 647 Flow Cytometry Assay Kit (Thermo Fisher Scientific, C10634). Following EdU staining, BrdU staining was performed according to the manufacturer’s instructions using the FITC BrdU Flow Kit (BD Biosciences, 559619). BrdU incorporation was detected using the FITC-conjugated anti-BrdU antibody (clone 3D4) provided in the kit. DNA content was analyzed by staining cells with 7-AAD.

For r>m chimeras, cell pellets were resuspended in blocking buffer containing goat anti–PDGFRα antibody (2 μg/mL; R&D Systems, AF1062) and incubated on ice for 30 min. Following primary antibody incubation, cells were washed once with FACS buffer and pelleted by centrifugation. Cell pellets were then resuspended in blocking buffer containing the following antibodies: PE/Cyanine5 anti-mouse CD45 antibody (clone 30-F11, BioLegend, 103109), PE/Cyanine5 TER-119 antibody (clone TER-119, eBioscience, 15-5921-81), APC/Cyanine7 anti-mouse CD31 antibody (clone 390, BioLegend, 102439), and PE-conjugated Donkey anti-Goat IgG (H+L) antibody (Invitrogen, 31860). Cells were incubated with the indicated antibodies for 30 min on ice, followed by one wash with FACS buffer. After washing, cells were pelleted by centrifugation and processed for fixation and permeabilization. EdU detection was performed according to the manufacturer’s instructions using the Click-iT Plus EdU Alexa Fluor 647 Flow Cytometry Assay Kit (Thermo Fisher Scientific, C10634). Following EdU staining, BrdU staining was performed according to the manufacturer’s instructions using the FITC BrdU Flow Kit (BD Biosciences, 559619). BrdU incorporation was detected using the PE/Cyanine7-conjugated anti-BrdU antibody (clone 3D4, BioLegend, 364117) purchased separately. EGFP from the donor rat cells was detected using the Alexa Fluor® 488 conjugated anti-GFP antibody (clone FM264G, BioLegend, 338007). DNA content was analyzed by staining cells with DAPI.

For m>r chimeras, cell pellets were resuspended in blocking buffer containing goat anti–PDGFRα antibody (2 μg/mL; R&D Systems, AF1062) and incubated on ice for 30 min. Following primary antibody incubation, cells were washed once with FACS buffer and pelleted by centrifugation. Cell pellets were then resuspended in blocking buffer containing the following antibodies: PE anti-rat CD45 antibody (clone OX-1, BioLegend, 202207), PE anti-rat erythroid cells antibody (clone OX-83, BioLegend, 250403), BV605 anti-rat CD31 antibody (clone TLD-3A12, BD Biosciences, 744359), and Brilliant Violet 421™ AffiniPure® Donkey Anti-Goat IgG (H+L) antibody (Jackson ImmunoResearch, 705-675-147). Cells were incubated with the indicated antibodies for 30 min on ice, followed by one wash with FACS buffer. After washing, cells were pelleted by centrifugation and processed for fixation and permeabilization. EdU detection was performed according to the manufacturer’s instructions using the Click-iT Plus EdU Alexa Fluor 647 Flow Cytometry Assay Kit (Thermo Fisher Scientific, C10634). Following EdU staining, BrdU staining was performed according to the manufacturer’s instructions using the FITC BrdU Flow Kit (BD Biosciences, 559619). BrdU incorporation was detected using the PE/Cyanine7-conjugated anti-BrdU antibody (clone 3D4, BioLegend, 364117) purchased separately. EGFP from the donor mouse cells was detected using the Alexa Fluor® 488 conjugated anti-GFP antibody (clone FM264G, BioLegend, 338007). DNA content was analyzed by staining cells with 7-AAD.

### Quantification and statistical analysis

#### PIP-seq analysis

Sequencing results were analyzed with PIPseeker v3.0.5 with default parameters (*pipseeker full --chemistry v4*). Each sample was aligned to two custom reference genomes generated with STAR --*runMode genomeGenerate*. The mouse reference was generated with GRCm39 genome and gencode.vM33 annotations, plus EGFP and tdTomato sequences. The rat reference was generated with BN7 genome and GCF_015227675.2 annotations, plus EGFP and tdTomato sequences. Each cell was assigned to either rat or mouse species based on the delta between the number of reads mapped to the rat vs mouse genomes (cells with delta < 10 were discarded).

Count matrices (sensitivity 2 or 3) were imported in Seurat^96^ for downstream analysis. Cells with mitochondrial transcript counts exceeding 5% were excluded from further analysis. Cells with the number of detected genes within the range of 500 < nFeature_RNA < 10,000 were retained. Each sample was analyzed using a standard Seurat workflow. Briefly, Seurat objects were normalized with *NormalizeData* and scaled with *ScaleData* using default parameters. Principal component analysis (PCA) was performed on the top 2000 highly variable genes, and elbow plots were generated to assess the contribution of individual principal components. The top 30 principal components were used for unsupervised clustering with the *FindNeighbors* and *FindClusters* functions. Non-linear dimensional reduction was performed with the *RunUMAP* function with the first 30 dimensions for data visualization. Differentially expressed genes for each cluster were identified using Seurat’s *FindMarkers* function with default parameters. Cluster identities were assigned by comparing cluster-specific marker genes with lineage markers reported in the literature.

Seurat objects derived from embryos of the same species but collected at different developmental stages were integrated using the reciprocal PCA (RPCA) method implemented in Seurat. Briefly, each dataset was normalized independently, and variable features were identified for each Seurat object. Integration anchors were then identified using the *FindIntegrationAnchors* function with the reduction parameter set to “rpca”. Datasets from different developmental stages of the same species were subsequently integrated using the *IntegrateData* function. Unsupervised clustering, marker gene identification, and cluster annotation were performed on the integrated objects using the standard workflow described above.

For each interspecies chimera, individual cells were mapped to both mouse and rat reference genomes, as illustrated in Fig. S9A. Cells were assigned to either mouse or rat origin based on the difference in the number of reads mapping to the respective genomes. Xeno rat and xeno mouse cells were isolated from r>m and m>r chimeras, respectively, using the *subset* function in Seurat. To minimize potential batch effects, Seurat object integration was performed separately for two batches of chimeras collected independently. In the first batch, xeno rat Seurat objects from E9.5 r>m chimeras (r>m_1, r>m_2, and r>m_3) were integrated with normal rat Seurat objects from E11.5 r>r chimeras (r>r_1 and r>r_2). In the second batch, xeno rat Seurat objects from E9.5 r>PRSm chimeras (r>PRSm_1 and r>PRSm_2) were integrated with normal rat Seurat objects from E11.5 r>r chimeras (r>r_3 and r>r_4). Both integrations were performed using the standard Seurat workflow described above. This batch-matched integration strategy enabled comparisons between xeno rat and normal rat cells while minimizing potential confounding effects arising from differences in sample processing between batches. Xeno mouse Seurat objects were similarly integrated with corresponding normal mouse datasets. Cluster annotation was then performed on the integrated Seurat objects to identify the four cranial mesenchyme subpopulations.

### Aligning developmental stages based on transcriptomic profiles

For the analysis shown in Fig. 4D, corresponding cranial mesenchyme subpopulations between mouse and rat were first identified by annotating clusters from the mouse and rat three stages-integrated single-cell datasets, respectively. For each mesenchymal subpopulation, pseudobulk transcriptomes were generated separately for each species at the corresponding dissection stage using the *AggregateExpression* function in the Seurat package. Aggregated counts were then normalized using Seurat’s default *NormalizeData* function. Normalized pseudobulk expression profiles for corresponding mesenchymal subpopulations were then subjected to principal component analysis (PCA) in R using the *prcomp* function. All embryos were visualized in PC1–PC2 space. In Fig. 4D, PC2 reflected developmental progression, as indicated by the sequential embryonic stages analyzed. Along this axis, E9.5 mouse embryos aligned most closely in linear distance with E11.5 rat embryos, and these stages were therefore considered developmentally matched based on transcriptomic similarity.

The same analysis pipeline was applied in Fig. 5D and Fig. 5F to align “normal” cells with “xeno” cells within the same species. However, the number of “xeno” cells was limited due to xenogeneic barriers, as described in the manuscript. To reduce noise arising from pseudobulking rare cell populations, the four mesenchymal subpopulations were therefore merged into a single pan-mesenchymal population, referred to as “cranial mesenchyme”. Principal component reflecting developmental progression were identified based on the continuous embryonic stages of the “normal” cells. The “xeno” cells were then aligned to specific embryonic stages of the “normal” cells according to their close distance along this PC axis.

### Identification of species biased genes by reciprocal mapping

We noted that the rat reference genome is less comprehensively annotated than the mouse reference genome, which could lead to inaccuracies in read assignment when mapping sequencing data to the rat genome alone. To address this issue, we adopted a reciprocal mapping strategy previously established in our comparative epigenomics studies of human and chimpanzee CNCC^55^. This approach minimizes difficult-to-control biases arising from differences in genome mappability and ambiguous liftOver events, thereby improving the robustness of species comparison.

Specifically, sequencing reads from mouse embryos were mapped to both mouse and rat reference genomes, and the same approach was applied to sequencing reads from rat embryos. Pseudobulked gene counts were generated from E9.5 mouse embryos and E11.5 rat embryos for corresponding cranial mesenchyme subpopulations. Pseudobulked gene counts derived from mapping reads to the mouse reference genome (mouse embryos and rat embryos mapped to the mouse genome), were imported into DESeq2 to identify species-biased genes. Genes with an adjusted p value < 0.01 and an absolute log₂ fold change > 0.5 (log₂ fold change > 0.5 or < −0.5) were considered significantly species biased (gene list 1). In parallel, pseudobulked gene counts derived from mapping reads to the rat reference genome (mouse embryos and rat embryos mapped to the rat genome), were imported into DESeq2 to identify species-biased genes using the same cutoff parameters (gene list 2). Genes identified in both lists with concordant directions of species bias were considered species-biased genes between mouse and rat.

### Gene Ontology analysis of differentially expressed genes between xeno and normal cells

For each chimera, the four mesenchymal subpopulations were merged into a single “cranial mesenchyme” population. Pseudobulked gene counts for each sample were imported into DESeq2 for differential gene expression analysis. Specifically, DESeq2 was used to test the effect of developmental environment, comparing xenogeneic environment in interspecies chimeras with normal environment in intraspecies chimeras. Genes with an adjusted p value<0.01 and an absolute log2 fold change> 0.5 (log2 fold change < −0.5 for downregulated genes or > 0.5 for upregulated genes) were considered significantly differential expressed. These genes were subjected to Gene Ontology (GO) enrichment analysis using the *enrichGO* function in the clusterProfiler package. Genes expressed in cranial mesenchyme were used as the background gene set for GO enrichment analysis.

### Procrustes distance-based MDS analysis of skeletal shape

3D coordinates for selected landmarks of craniofacial bones were obtained using Amira 3D 2021.1 software. For each bone, the landmark coordinates matrix was centered, Procrustes aligned, and scaled to remove size differences. Next Procrustes distance matrix was calculated for individual mandible (analysis in Fig. 2H, Fig. 3H, Fig. S2G, Fig. S4B and Fig. S5E). Lastly, principal component analysis was performed on such distance matrix to obtain MDS (Multidimensional Scaling) map of the skeletal shape differences.

### Morphometric analysis of craniofacial bones using MeshMonk

Morphometric differences in cranial bone surfaces between wild-type mouse and rat embryos were analyzed using MATLAB 2025b. The MeshMonk toolbox^50^ was used to perform non-rigid registration of a representative template mesh for each mouse cranial bone onto the corresponding rat bone meshes. Following registration, each target sample was represented using the shared topology of the template mesh, such that vertices on the registered surfaces serve as spatially dense analogues of traditional anthropometric landmarks.

Subsequent statistical analyses were performed using in-house MATLAB scripts. Generalized Procrustes Analysis (GPA) was first applied to align landmarks for each bone to their mean shape and scale them to unit size. Dimensionality was reduced by projecting landmark coordinates onto principal components (PCs) explaining 96% of the total shape variation. The partial effect of the ‘species’ covariate on bone shape was assessed using partial least-squares regression (PLSR), with statistical significance evaluated by permutation testing (10,000 permutations) of the partial effect size (partial R²), as described in Shrimpton et al^97^. To evaluate localized shape differences, the PC projection was inverted and partial R² values were computed for each surface vertex. Regression coefficients, representing species-associated shape differences between mouse and rat, were visualized as surface color maps indicating displacement along the surface normal at each vertex (blue, inward; red, outward).

### Quantification of mandible size and shape using anatomically interpretable metrics

For the analyses presented in Figs. 2G, 2I, 3G, 3I, S3C and S3H, we defined three metrics (Volume, Length, and Height) to quantify mandible size and four metrics (Angle 1, Angle 2, Ratio 1, and Ratio 2) to quantify mandible shape. For each reconstructed mandible, the three-dimensional coordinates of 18 anatomical landmarks (Fig. S2F) were exported from Amira as tab-delimited text files. Mandible volume was calculated from the three-dimensional surface mesh of each segmented hemimandible exported from Amira, using a custom Python script. Each mesh was split into connected components, components with fewer than 10 faces were discarded as segmentation debris, and each remaining component was repaired into a closed, manifold surface with MeshFix^98^. The enclosed volumes of all repaired components were summed (total volume) and converted from voxel units to mm³ using the 15-µm isotropic voxel size of the micro-CT scans. Vascular canals and foramina were not filled, so the value is the volume enclosed by the bone surface rather than that of a shrink-wrapped outer envelope. Mandible length and height were defined as the Euclidean distances between landmarks 2 and 13 and between landmarks 9 and 17, respectively. For mandible shape quantification, Angle 1 was defined as the angle between the coronoid and condylar processes, whereas Angle 2 was defined as the angle between the condylar and angular processes. Ratio 1 (A/B) was calculated by dividing the distance between landmarks 7 and 9 (A) by the distance between landmarks 11 and 12 (B). Similarly, Ratio 2 (C/D) was calculated by dividing the distance between landmarks 16 and 17 (C) by the distance between landmarks 12 and 13 (D). The use of angular measurements and length ratios enabled quantitative comparison of mandible shape independently of absolute mandible size.

### Quantification of E2F4 nuclear-to-cytoplasmic ratios (N/C ratio) in donor cells

For the analyses presented in Figs. 6C, 6D and S12 A-F, E2F4 subcellular localization was quantified in donor cells from confocal images of immune-stained tissue sections using a custom written Fiji macro. Donor mouse and donor rat cells were identified by EGFP and tdTomato fluorescence, respectively. EGFP or tdT fluorescence was used to delineate the whole-cell compartment of donor cells, whereas DAPI staining was used to define the nuclear compartment.

To generate whole-cell masks, EGFP or tdT images were subjected to Gaussian filtering (σ = 1 pixel), rolling-ball background subtraction (radius = 100 pixels), and automatic thresholding using Li’s method, followed by morphological closing, hole filling, and removal of small objects. Nuclear masks were generated from DAPI images by Gaussian filtering (σ = 1 pixel), rolling-ball background subtraction (radius = 30 pixels), contrast normalization, and automatic thresholding using Li’s method, followed by hole filling and watershed segmentation.

For each segmented donor cell object, the nuclear compartment was defined as the intersection of the whole-cell and DAPI masks, whereas the cytoplasmic compartment was defined by subtracting the nuclear mask from the corresponding whole-cell mask. These compartment-specific masks were applied to the original E2F4 fluorescence channel to measure mean E2F4 fluorescence intensities within the nuclear and cytoplasmic compartments. When multiple segmented regions were identified within a compartment, an area-weighted mean fluorescence intensity was calculated. The E2F4 nuclear-to-cytoplasmic (N/C) ratio was subsequently calculated by dividing the mean nuclear E2F4 fluorescence intensity by the mean cytoplasmic E2F4 fluorescence intensity for each donor cell object.

This quantification workflow was applied to four anatomical regions (cranial mesenchyme of the first branchial arch, neural tube, otic vesicle, and surface ectoderm) in E11.5 r>r, E9.5 r>m, E9.5 m>m and E11.5 m>r chimeras, with three independent chimeras analyzed for each condition.

---

**Figure S1.**
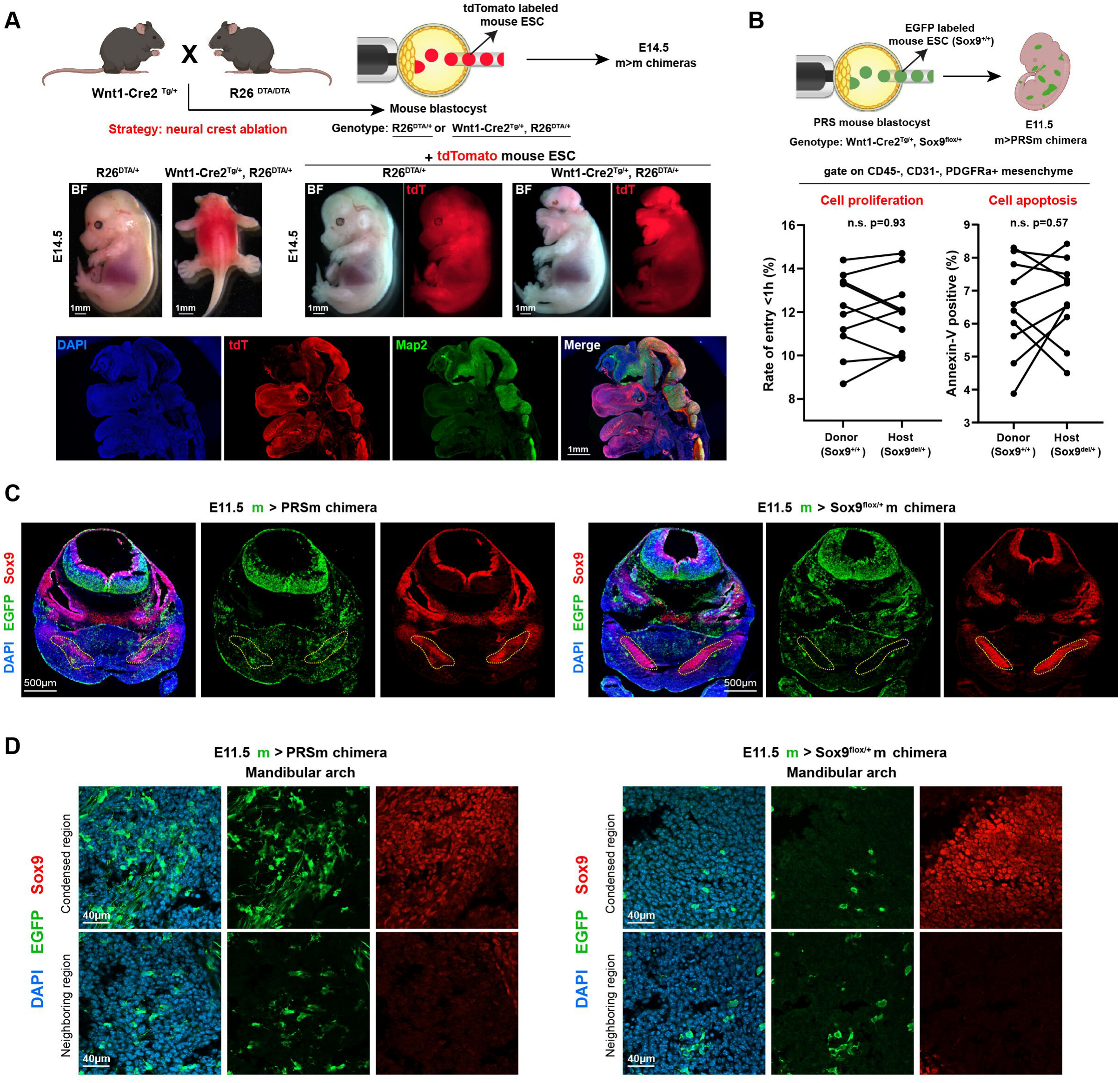
Lowering *Sox9* dosage creates a mandibular niche that enables donor cell dominance without host cell ablation. **(A)** Neural crest ablation increases facial chimerism but does not restore normal craniofacial development in m>m chimeras. Top: Schematics of neural crest ablation strategy to open organ niche in host mouse embryos. Middle: Bright field and fluorescent views of E14.5 embryos and chimeras, with genotypes annotated above. Bottom: Head sections from m> Wnt1-Cre2 ^Tg/+^, R26 ^DTA/+^ m chimera with tdT marking donor mouse cells. MAP2 (pan-neuron marker) staining is shown to highlight high chimerism in the mid-and hind-brain regions, in addition to face. **(B)** Paired analysis of donor and host cranial mesenchyme from E11.5 m>PRSm chimeras. Cell proliferation and cell apoptosis were analyzed. Statistical significance was assessed using paired two tailed t-test. n.s., not statistically significant. **(C)** Transverse sections of the mandibular arch from E11.5 m>m chimeras stained for DAPI, EGFP (donor mouse cells) and SOX9. The section plane where maximal mesenchymal condensation area can be observed is shown. Mesenchymal condensation region is highlighted with yellow dashed line. Two host embryos with different genotypes are shown (PRS mouse host shown on the left, *Sox9*^flox/+^ mouse host shown on the right). **(D)** Magnified view of mandibular arch from chimeras shown in Figure S1C, with genotypes of host embryos indicated on top. For each chimera, a representative condensed region (SOX9^+^) and a neighboring non-condensed region (SOX9^-^) are shown. EGFP signal was used to identify donor mouse cells for chimerism quantification.

**Figure S2.**
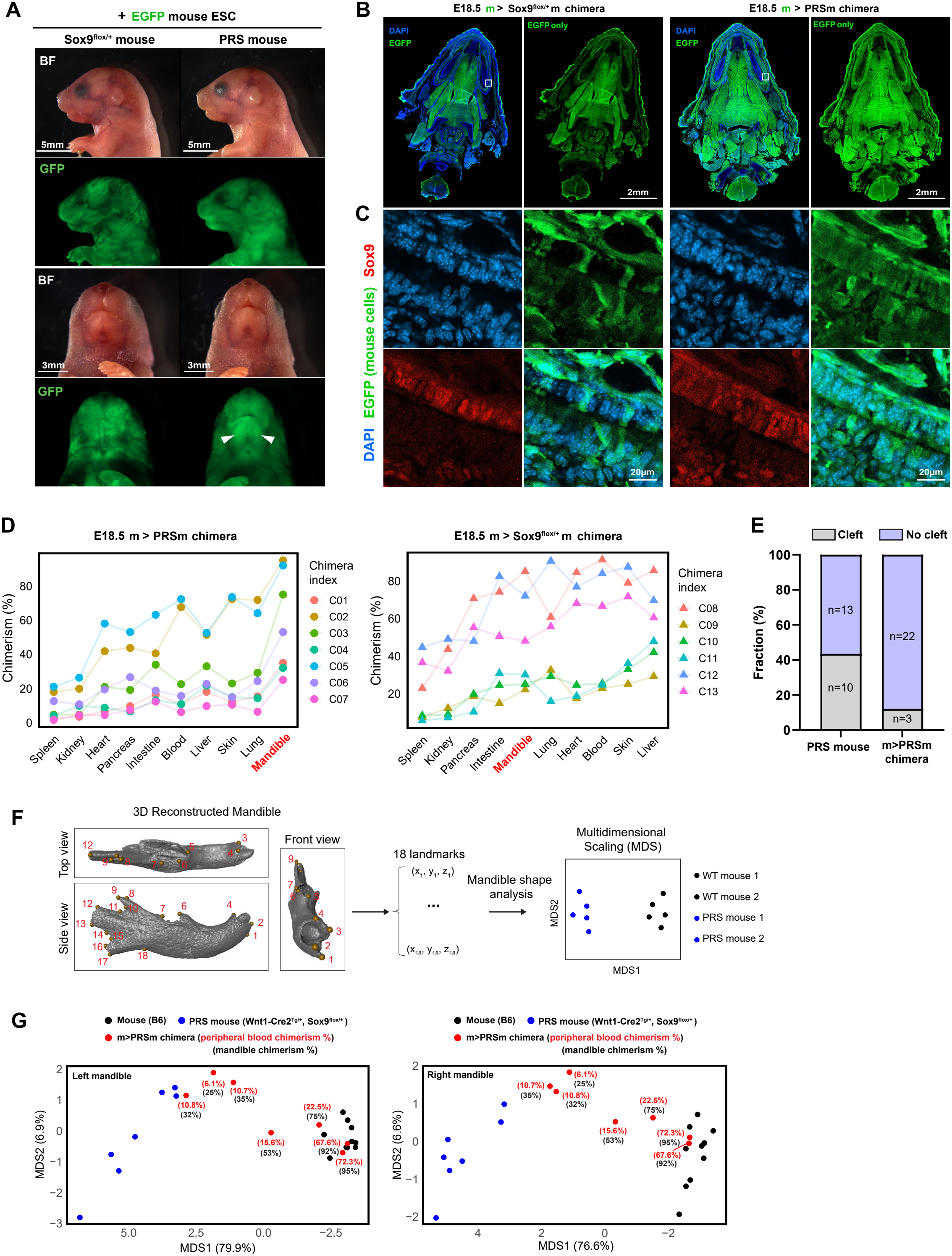
Characterization of mandible complementation and skeletal defect rescue in intraspecies m>PRSm chimeras. **(A)** Side views and oral views of heads from two E18.5 m>m chimeras. Embryo genotypes are annotated for each animal. White arrowheads point to the increased contribution of the donor cells (green) into the lower jaw in m>PRSm chimeras. **(B)** Transverse section of E18.5 m>m chimeras stained for DAPI and EGFP (donor mouse cells). The section plane where maximal mandible area can be seen was chosen to present. **(C)** Magnified view of regions enclosed in white boxes from Figure S2B. SOX9⁺ monolayer cells delineate the periosteum, while SOX9⁻ and SOX9^low^ cells correspond to osteoblasts or osteocytes. **(D)** Chimerism analysis of ten organs from seven m>PRSm (left) and six m>*Sox9*^flox/+^ m (right) chimeras, measured by ddPCR and shown for individual chimeric embryos (labelled C01-C13). For clarity, organs from the same chimera are shown in the same color and connected. The chimerism was determined by ddPCR. See Methods for details. **(E)** Fraction of embryos with cleft palate defect at E18.5. PRS mouse (left) and m>PRSm chimeras (right) are compared. **(F)** Schematic of 3D landmark based mandible shape quantification using multidimensional scaling (MDS) method. **(G)** Multidimensional scaling (MDS) analysis of left mandible and right mandible morphology differences between embryos from three different conditions. The values in the brackets indicate the PBMC chimerism of each m>PRSm chimera.

**Figure S3.**
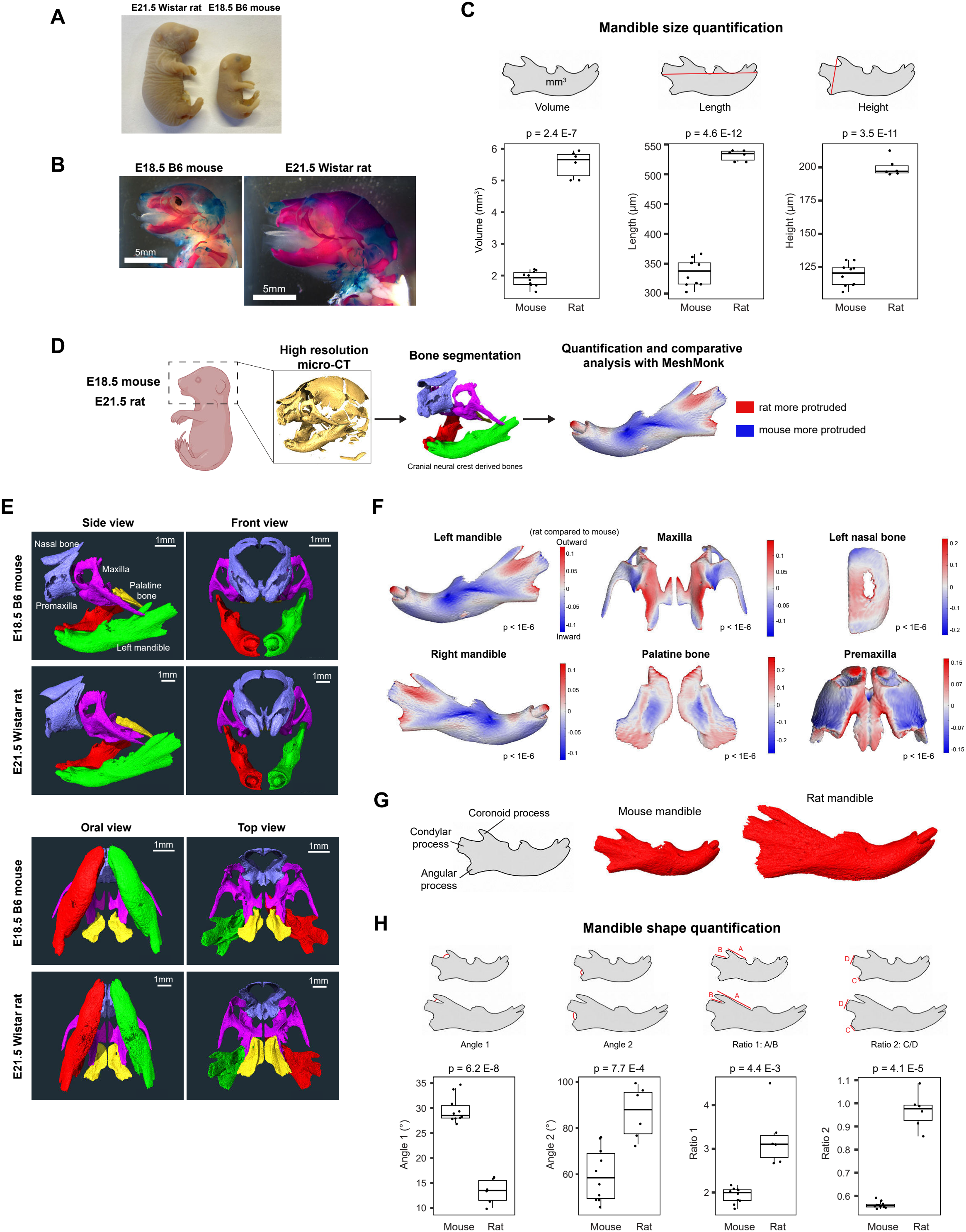
Pre-neonatal mouse and rat facial skeletons exhibit size and shape differences. **(A)** Gross morphology of Wistar rat embryo and B6 mouse embryo at pre-neonate stage. **(B)** Skeletal staining of E18.5 B6 mouse and E21.5 Wistar rat embryos. Alcian Blue staining marks cartilage (blue), while Alizarin Red staining marks mineralized bone (red). **(C)** Comparison of mandible size difference between mouse and rat. Schematics illustrating each size metric are shown above the corresponding quantification. Statistical significance was assessed using unpaired two tailed t-test. **(D)** Workflow of cranial skeleton morphometric analysis from mouse and rat pre-neonatal stage embryos. See Methods for details. **(E)** 3D reconstructed micro-CT images showing different views of cranial neural crest derived bones from E18.5 B6 mouse and E21.5 Wistar rat embryos. Corresponding mouse and rat bones were scaled to the same size. Each bone was segmented and pseudo-colored in different color. Green: left mandible; red: right mandible; blue: premaxilla and nasal bones; magenta: maxilla; yellow: palatine bone. **(F)** Craniofacial bone shape divergence between stage matched E18.5 B6 mouse and E21.5 Wistar rat embryos (n=10 for B6 mouse, n=6 for Wistar rat). Six facial bones were compared using mouse morphology as a baseline. Blue and red colors represent local depression and protrusion of the bone surface, respectively. See also Movies S1-S5. **(G)** Side view of segmented mouse and rat mandibles from an E18.5 B6 embryo and an E21.5 Wistar embryo, respectively. Images are shown at the same scale, with the coronoid, condylar, and angular processes annotated. **(H)** Quantification of mandibular shape differences between mouse and rat using four anatomically interpretable metrics. Schematics illustrating each metric are shown above the corresponding quantification. Statistical significance was assessed using unpaired two tailed t-test.

**Figure S4.**
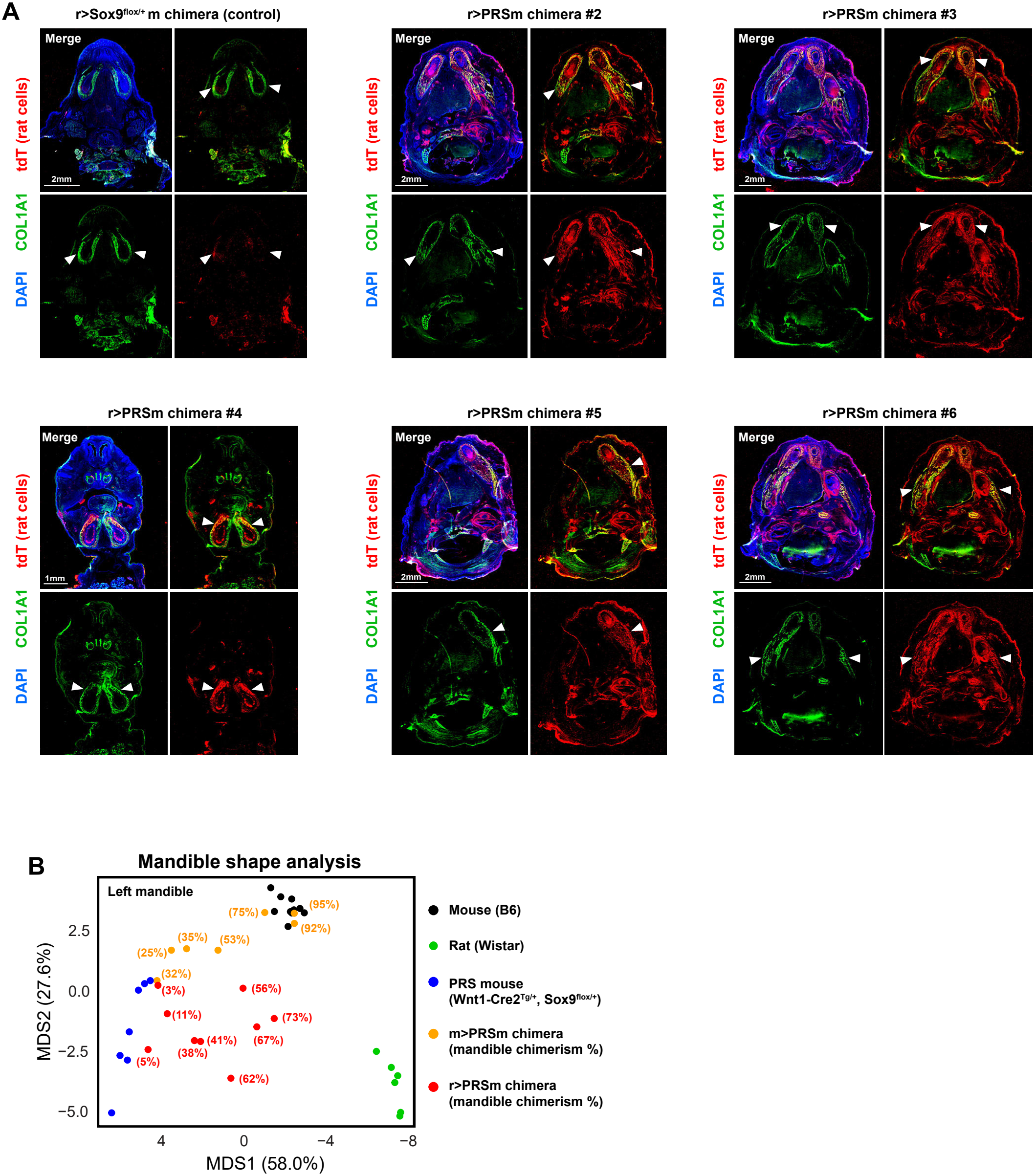
Additional characterization of rat mini jaws. **(A)** Transverse section of E18.5 r>m chimeras stained for DAPI, tdTomato (donor rat cells) and COL1A1 (osteoblast in mandible). One control chimera (*Sox9*^flox/+^ mouse host) and five additional rat mini jaws (PRS mouse hosts) are shown. **(B)** Multidimensional scaling (MDS) analysis of left mandible shape across embryos from five experimental conditions. For this analysis, all mandibles were scaled to the same size to facilitate shape comparisons. Values in parentheses indicate the mandible chimerism of each m>PRSm and r>PRSm chimera.

**Figure S5.**
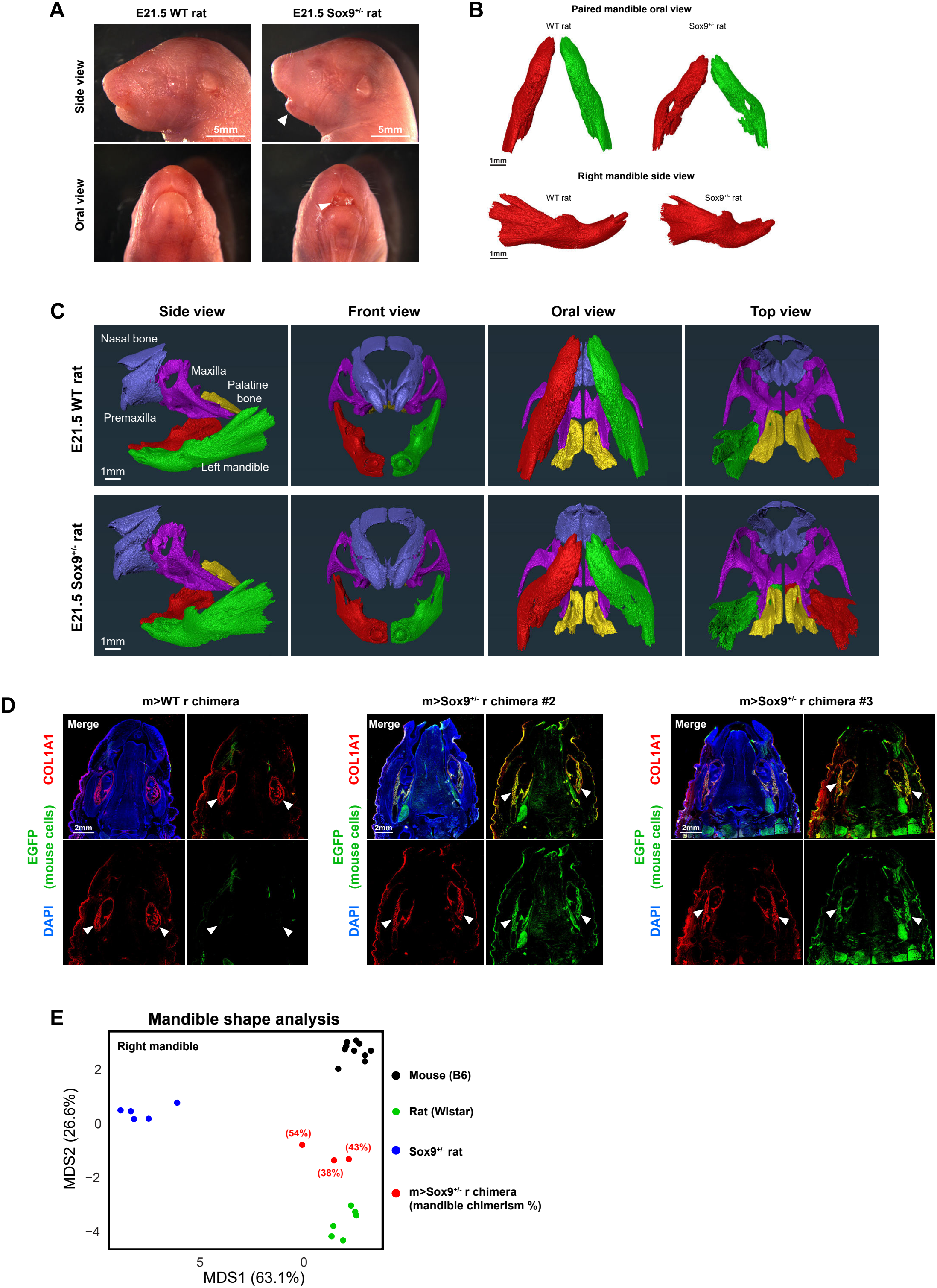
Phenotypic characterization of *Sox9*^+/-^ rat embryo and additional characterization of mouse mega jaws. **(A)** Side and oral views of WT and *Sox9*^+/-^ rat embryo at E21.5. White arrowheads indicate the hypoplastic mandible and open mouth in the *Sox9*^+/-^ embryo, which resembles PRS mouse phenotype. **(B)** 3D reconstructed micro-CT images showing paired mandibles and isolated right mandibles from WT and *Sox9*^+/-^ rat embryos. **(C)** 3D reconstructed micro-CT images showing different views of cranial neural crest derived bones from E21.5 WT and *Sox9*^+/-^ rat embryos. Each bone was segmented and pseudo-colored in different color. Green: left mandible; red: right mandible; blue: premaxilla and nasal bones; magenta: maxilla; yellow: palatine bone. **(D)** Transverse section of E21.5 m>r chimeras stained for DAPI, EGFP (donor mouse cells) and COL1A1 (osteoblast in mandible). One control chimera (WT rat host) and two additional mouse mega jaws (*Sox9*^+/-^ rat hosts) are shown. **(E)** MDS analysis of right mandible shape in WT mouse, WT rat, *Sox9*^+/-^ rat and m> *Sox9*^+/-^ r chimera. Values in parentheses indicate the mandible chimerism of each m> *Sox9*^+/-^ r chimera.

**Figure S6.**
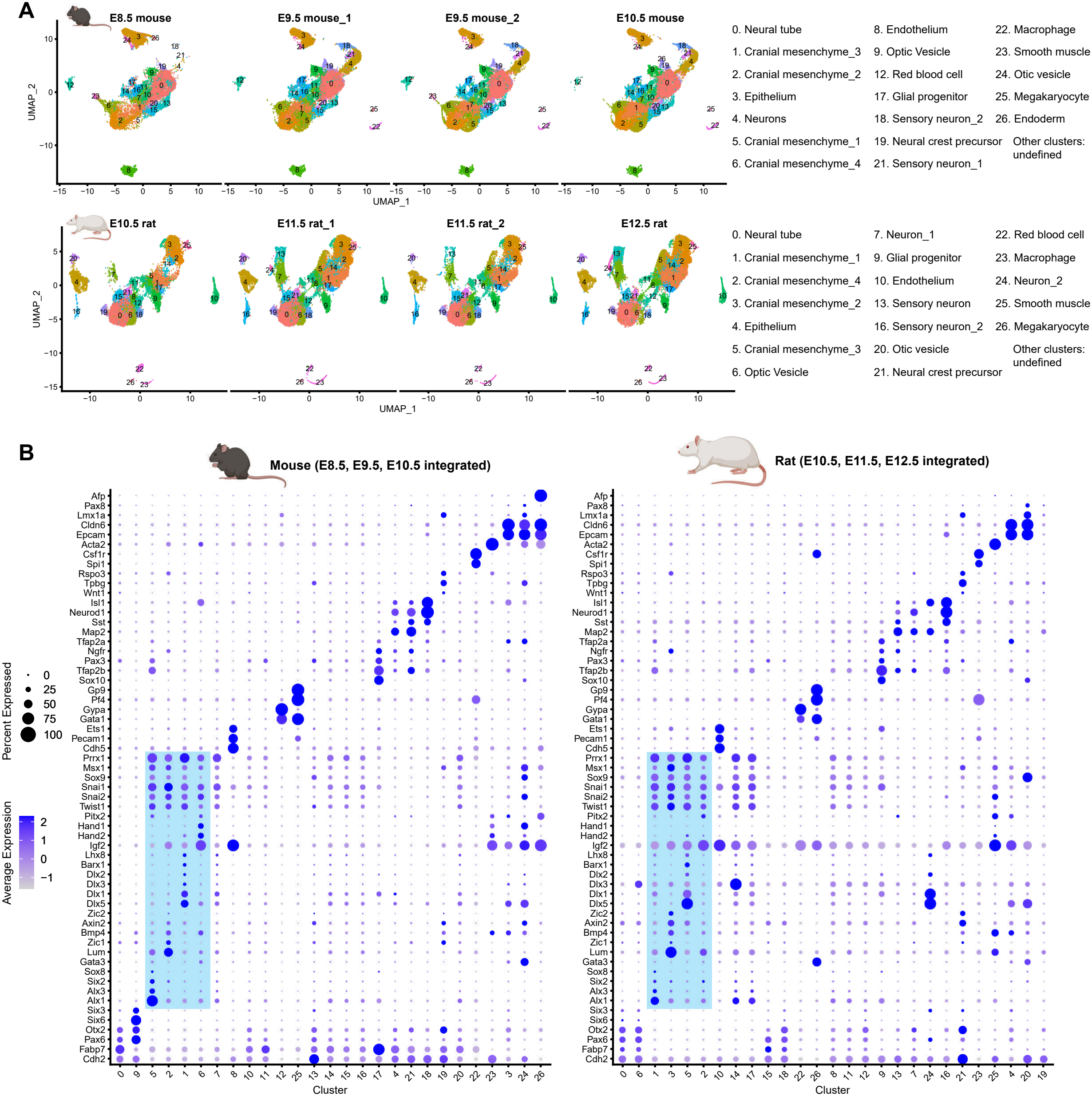
Cell type annotation of mouse and rat embryonic head scRNA-seq data. **(A)** UMAP of integrated scRNA-seq data showing 27 clusters identified in mouse (top) and rat (bottom) embryonic heads. UMAPs were split to show each embryo. Cell type annotations for each cluster are shown on the right. The cluster numbers were ranked by cell numbers within each cluster. **(B)** Dot plots showing the expression of key lineage-specific markers in 27 clusters identified from mouse and rat embryonic heads. Four cranial mesenchyme subpopulations are highlighted with blue boxes. Dot size: percentage of cells in which the gene was detected. Dot color: scaled average expression.

**Figure S7.**
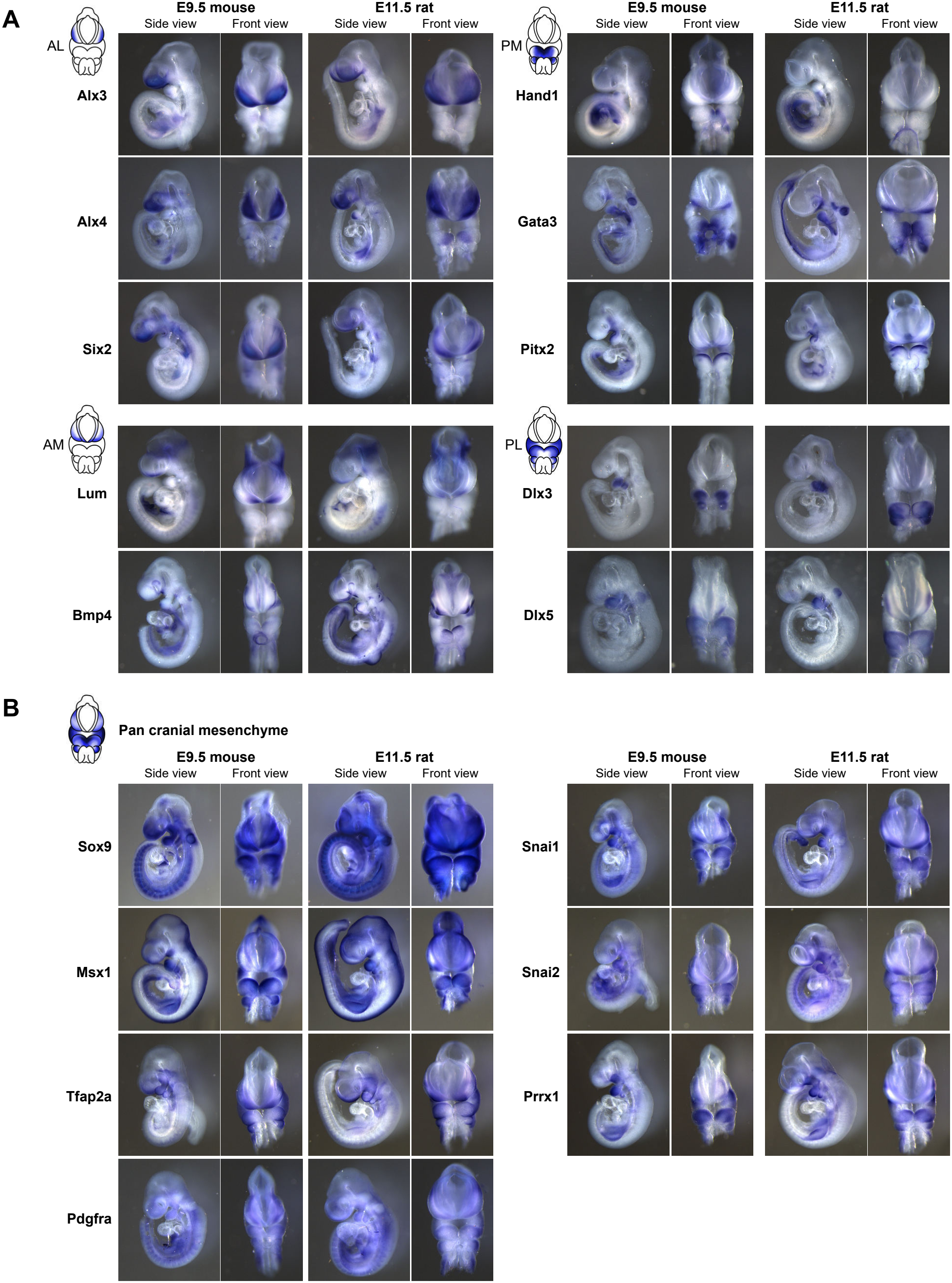
Validation of marker genes defining four cranial mesenchyme subpopulations. **(A)** Whole-mount in-situ hybridization of additional genes marking four cranial mesenchyme subpopulations described in Figure 4E. Both side view and front views are shown. Schematics indicate the corresponding spatial expression pattern. **(B)** Whole-mount in situ hybridization analysis of pan cranial mesenchyme marker genes shown in Figure 4E.

**Figure S8.**
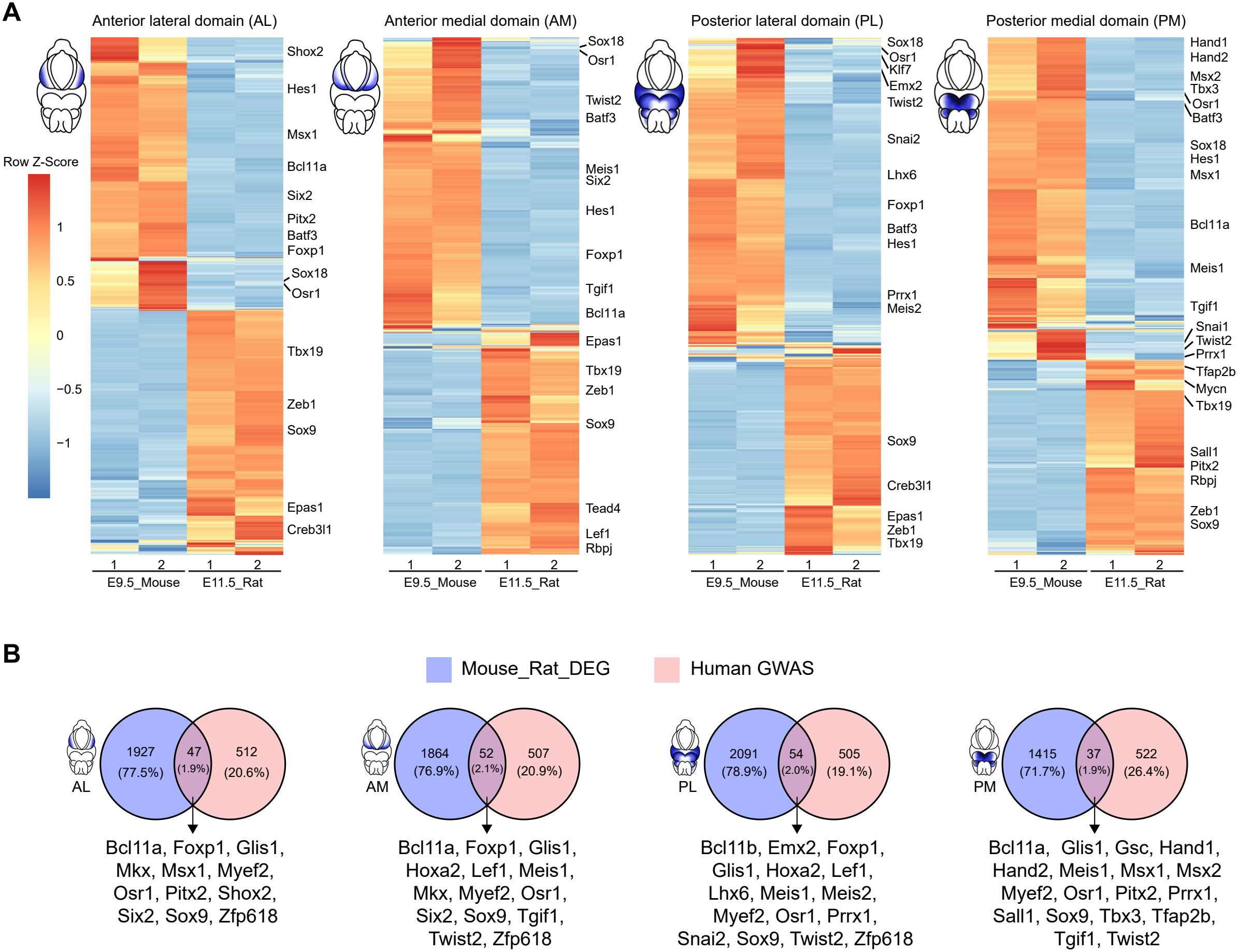
Identification of genes with species-biased expression patterns in four spatially distinct subpopulations of cranial mesenchyme. **(A)** Heatmaps showing genes with mouse- or rat-biased expression in each cranial mesenchyme subpopulation. Biased expression was defined by log_2_FC>0.5 and adjusted p-value <0.01. Each column represents an individual embryo. Colors show pseudobulk gene expression levels scaled by row. Transcription factors are highlighted in black. **(B)** Venn diagram showing the overlap between mouse-rat biased gene sets and significant genes associated with human normal-range facial variation through GWAS. Transcription factors were highlighted. *Sox9* was identified in all subpopulations. DEG: Differentially expressed genes. The abbreviation of each cranial mesenchyme subpopulation is shown below the schematic.

**Figure S9.**
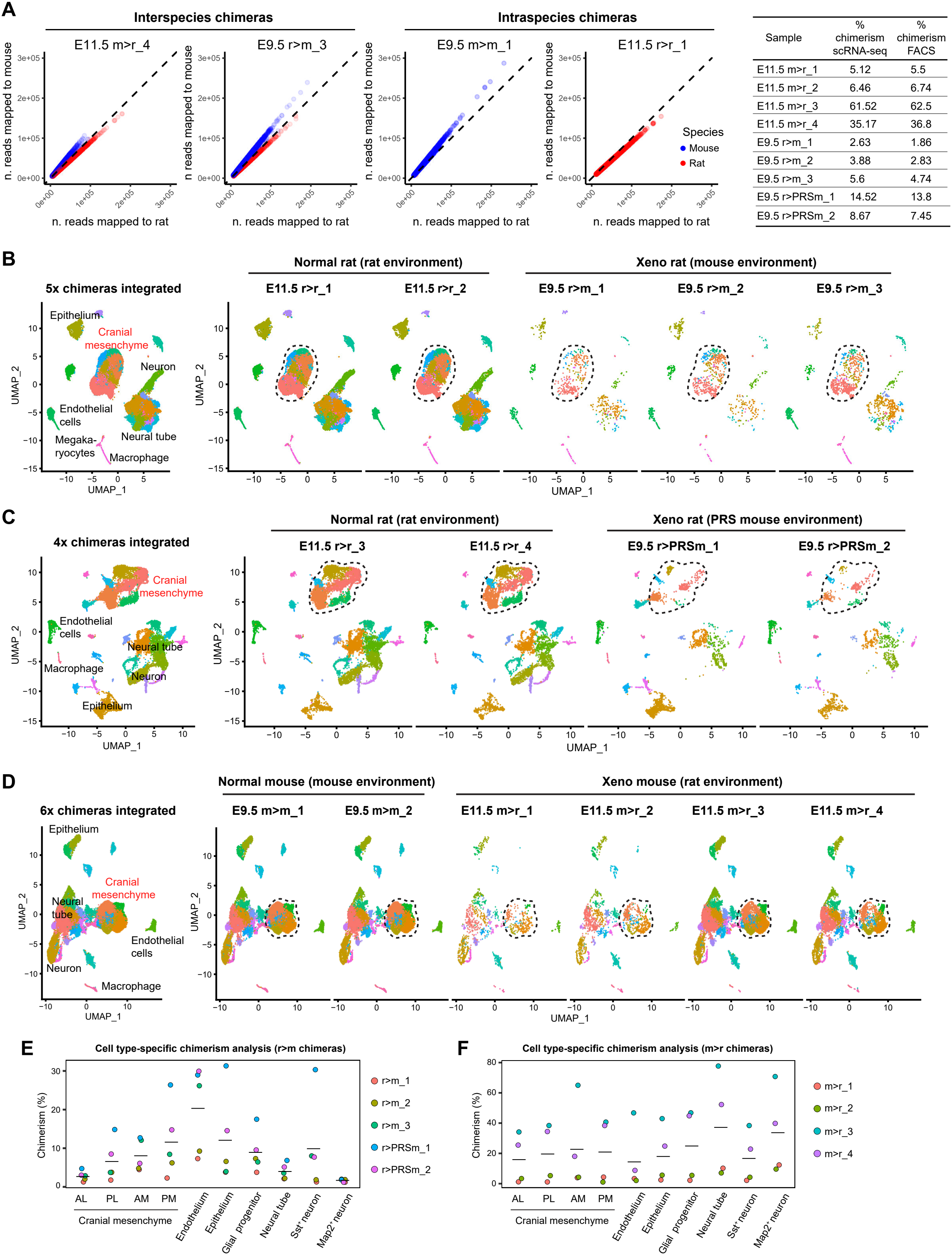
Cell type annotation and cell type specific chimerism analysis of interspecies chimeras by scRNA-seq. **(A)** Representative scatter plots showing number of mapped reads of each single cell when mapped to either mouse or rat reference genomes. Four types of chimeras are shown to highlight the species separation. A table comparing the chimerism estimated from scRNA-seq data analysis and chimerism estimated from flow cytometry are shown on the right. **(B)** Integrated scRNA-seq analysis of rat cells from two intraspecies chimeras and three interspecies chimeras (WT mouse hosts). Both aggregated and separated UMAPs are shown. Cranial mesenchyme is highlighted by a dashed circle. **(C)** Integrated scRNA-seq analysis of rat cells from two intraspecies chimeras and two interspecies chimeras (PRS mouse hosts). Both aggregated and separated UMAPs are shown. Cranial mesenchyme is highlighted by a dashed circle. **(D)** Integrated scRNA-seq analysis of mouse embryonic heads from two intraspecies chimeras and four interspecies chimeras (WT rat hosts). Both aggregated and separated UMAPs are shown. Cranial mesenchyme is highlighted by a dashed circle. **(E, F)** Cell type specific chimerism across ten major cell types in r>m or r>PRSm chimeras (E) and m>r chimeras (F). Each dot represents an individual chimera, black bars indicate the mean.

**Figure S10.**
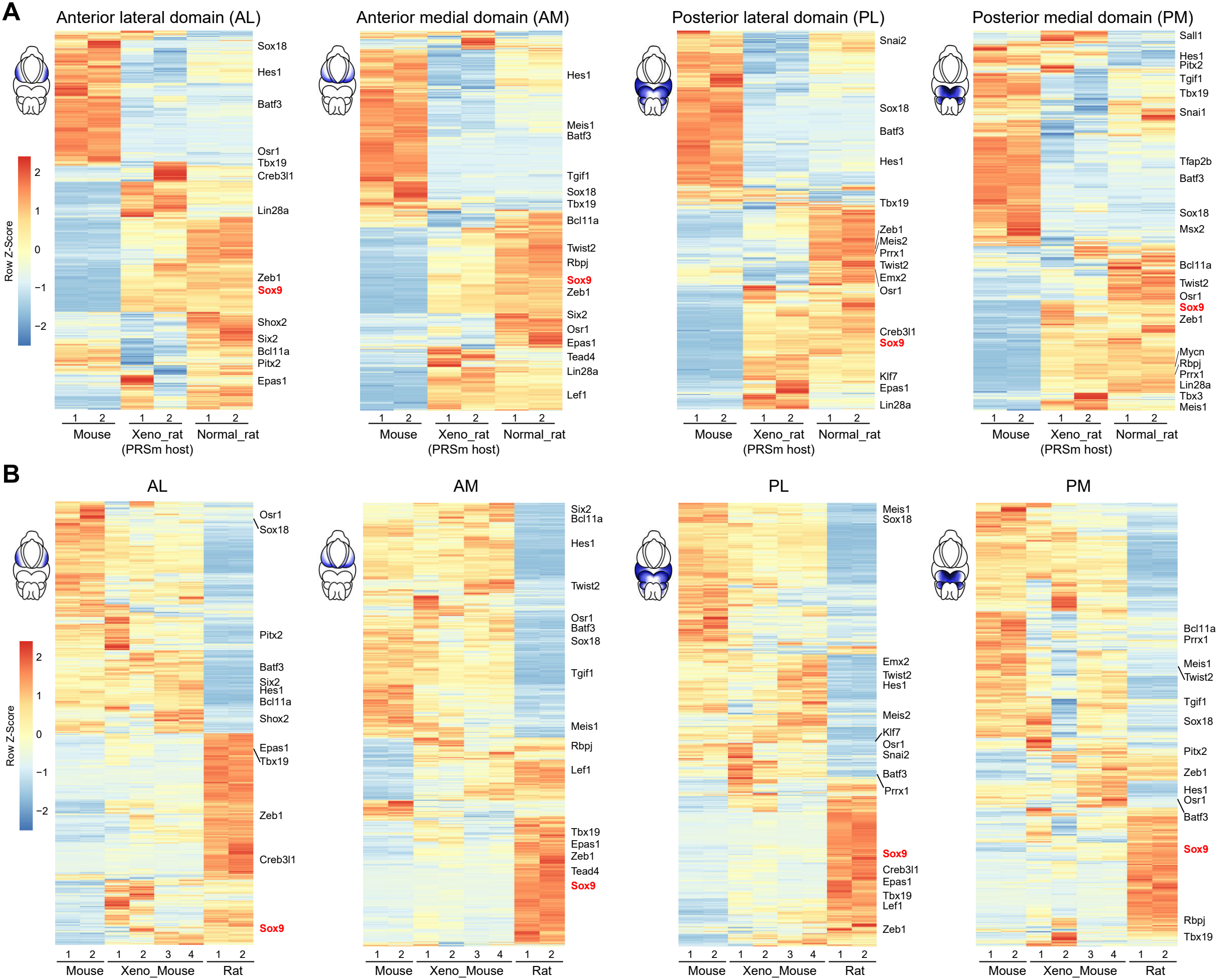
Preservation of species-biased gene expression in interspecies chimeras. **(A)** Heatmaps showing gene expression of species-biased gene sets in four cranial mesenchyme populations. Expression values from six different embryos are shown, each in a separate column. Two Xeno_rat columns represent rat cells that were developed in the PRS mouse embryos from r>PRSm chimeras and collected at E9.5. Transcription factor genes are highlighted in black; *Sox9* is highlighted in red to demonstrate the consistent preservation of species biased gene expression pattern in xenogeneic environment. **(B)** Same as in (A), with eight embryos shown in total. Four Xeno_Mouse columns represent mouse cells that were developed in the rat embryos from m>r chimeras and collected at E11.5.

**Figure S11.**
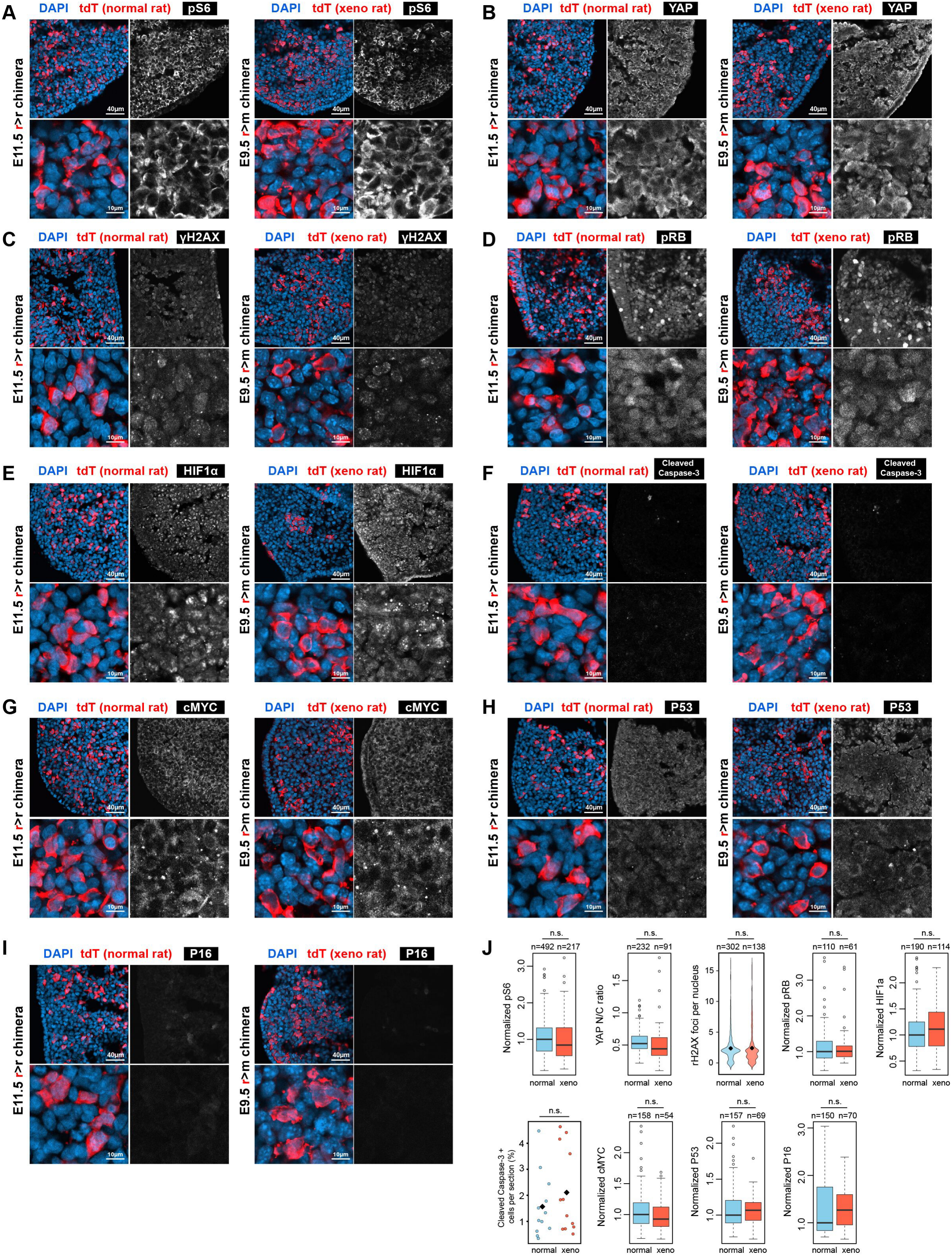
Comparison of major growth and proliferation associated signalling pathways in rat cells developing in physiological and xenogeneic environments (A-I) Transverse section of the first branchial arch from E11.5 r>r chimeras and E9.5 r>m chimeras stained for DAPI, tdT (rat cells) and different markers representing the activity of major housekeeping gene expression pathways. (A) Phosphorylated ribosomal protein S6 (pS6), a readout for assessing the activity of mTORC1. (B) YAP, a marker for assessing the activity of Hippo pathway. (C) γ-H2AX, a readout for assessing DNA damage. (D) Phosphorylated retinoblastoma protein (pRB), a key regulator for assessing cell cycle progression. (E) HIF-1α, a marker for assessing the activity of Hypoxia pathway. (F) Cleaved caspase-3, a readout for assessing apoptosis. (G) cMYC, a key regulator for assessing cell competition. (H) P53, a key sensor for assessing cellular stress. (I) P16, a key readout for assessing cellular senescence and cell cycle arrest. **(J)** Quantification of the immunostaining results shown in (A-I). Quantification was performed at the single-cell level. n.s., not statistically significant.

**Figure S12.**
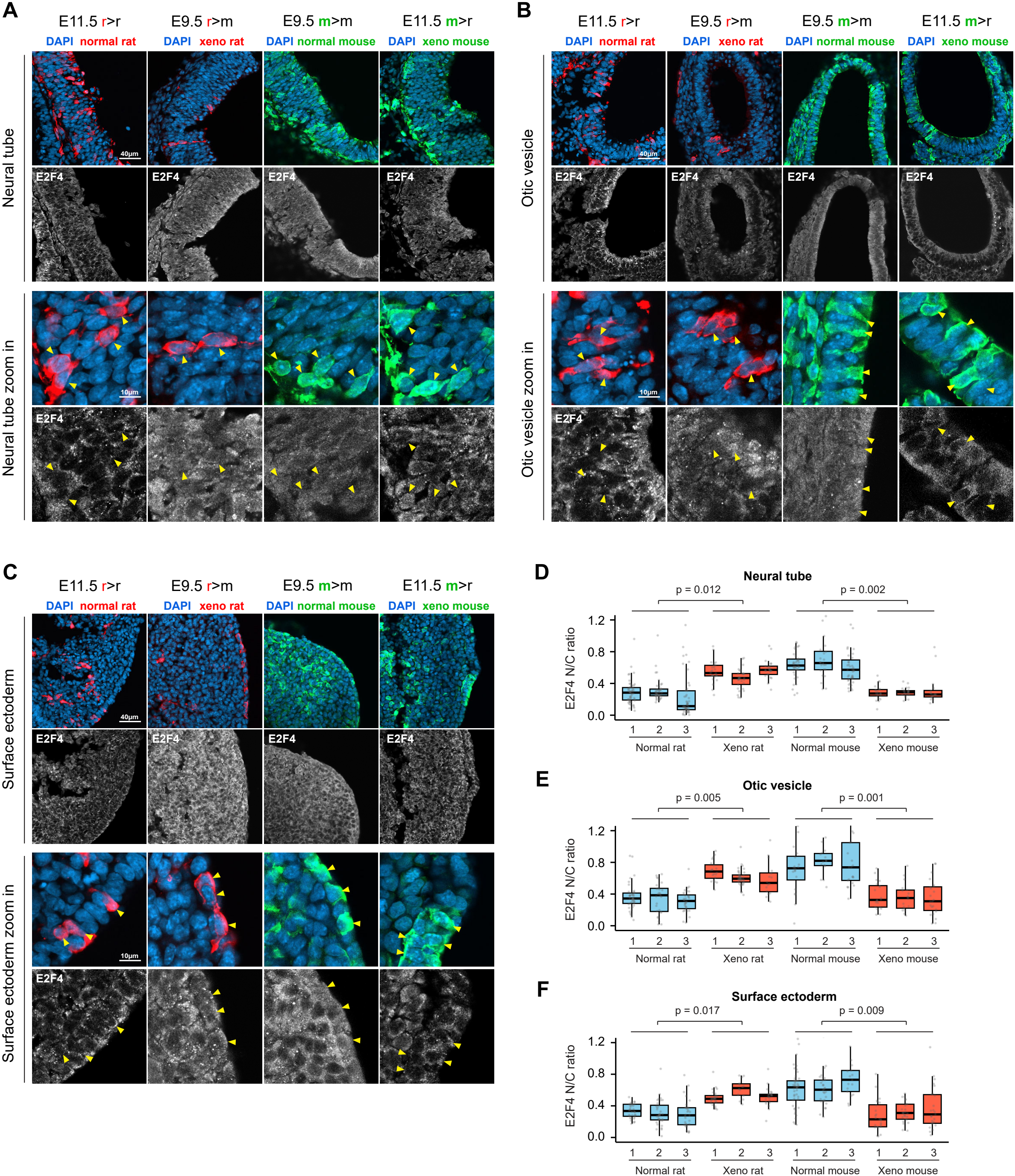
Host-dependent modulation of E2F4 subcellular localization extends beyond the cranial mesenchyme (A-C) Transverse sections of the neural tube (A), otic vesicle (B) and surface ectoderm (C) from intraspecies (E11.5 r>r, E9.5 m>m) and interspecies (E9.5 r>m, E11.5 m>r) chimeras. Tissues were stained for donor cells (tdT for donor rat cells and EGFP for donor mouse cells) and E2F4. Higher-magnification images are shown below. Arrowheads indicate donor cells. **(D-F)** Quantification of E2F4 nucleus/cytoplasm (N/C) ratio in donor cells within the neural tube (D), otic vesicle (E), and surface ectoderm (F) of chimeras. Three chimeras were analyzed for each condition. In the boxplot, the center line denotes the median, the box represents the interquartile range (25th–75th percentiles), and whiskers extend to the minimum and maximum values. Statistical significance was assessed using unpaired two tailed Welch’s t-test.

**Figure S13.**
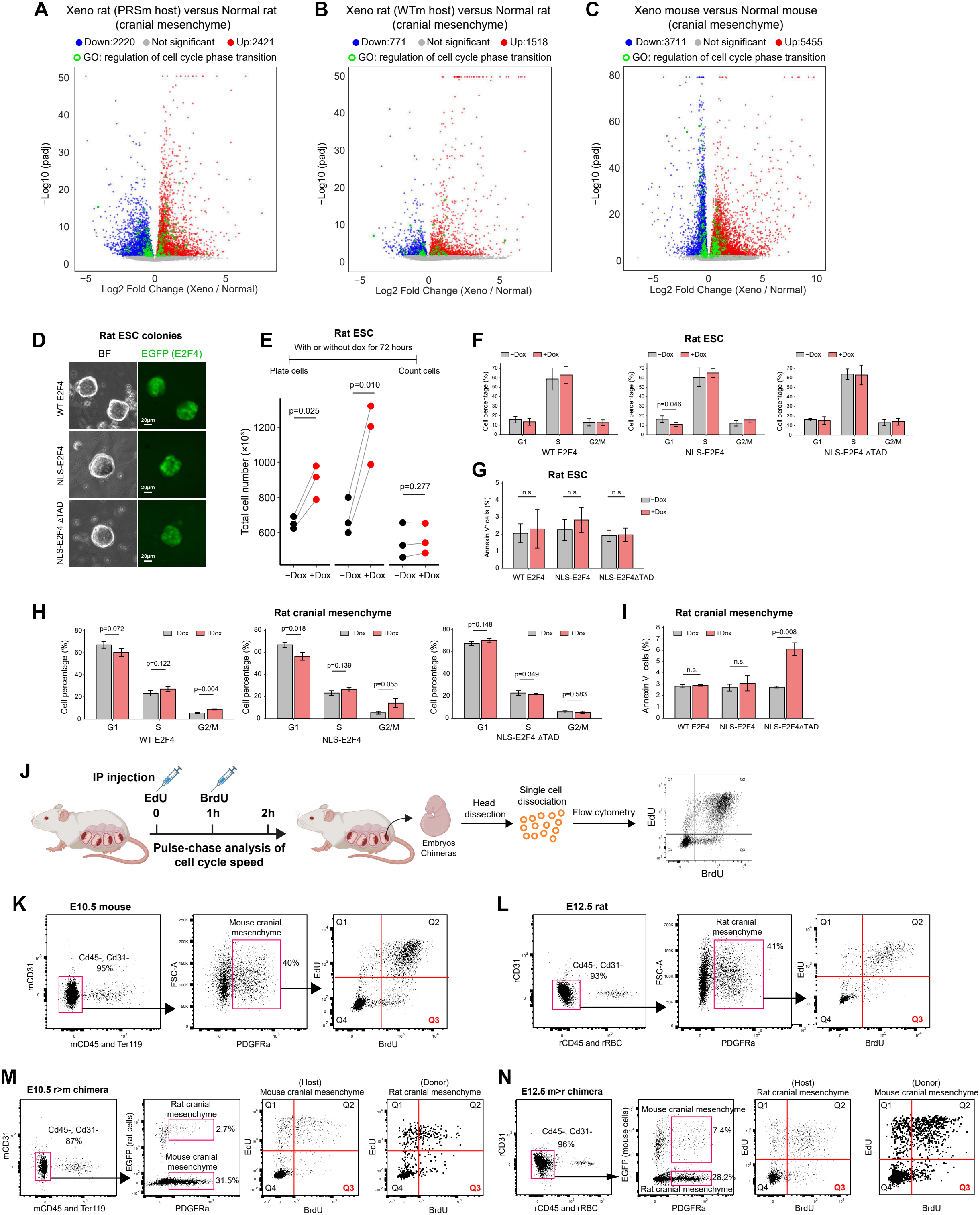
Functional characterization of E2F4 in cell cycle regulation and cell cycle dynamics in interspecies chimeras (A-C) Volcano plots showing differentially expressed genes between Xeno rat (PRS mouse host) and Normal rat cells (A), Xeno rat (WT mouse host) and Normal rat cells (B), Xeno mouse (WT rat host) and Normal mouse cells (C) within the cranial mesenchyme lineage. Significantly upregulated (red, padj<0.05) and downregulated genes (blue, padj<0.05) were highlighted. Differentially expressed genes associated with the Gene Ontology term “regulation of cell cycle phase transition” are outlined in green. The numbers of up- and down-regulated genes are annotated on top. **(D)** Representative fluorescent images showing the subcellular localization of E2F4 variants in rat ESCs following doxycycline induction. **(E)** Quantification of rat ESC cell numbers with or without doxycycline induction of the indicated E2F4 variants, assessing their effects on cell proliferation. Statistical significance was assessed using paired two tailed t-test. **(F, G)** Cell cycle (F) and cell death (G) analysis of rat ESCs expressing the indicated E2F4 variants with or without doxycycline induction. **(H, I)** Cell cycle (H) and cell death (I) analysis of rat cranial mesenchyme expressing the indicated E2F4 variants with or without doxycycline induction. **(J)** Workflow of cell cycle analysis of cranial mesenchyme in developing embryos and chimeras. EdU and BrdU pulse-chase labeling is followed by head dissection and flow cytometry analysis gated on cranial mesenchyme, allowing for estimation of rate of S-phase entry. **(K-L)** Representative flow cytometry plots showing gating strategy to analyze cranial mesenchyme cells from mouse (K) and rat (L) embryos. EdU/BrdU plots were used to estimate cell cycle characteristics. **(M-N)** Representative flow cytometry plots to show gating strategy to separate rat and mouse cranial mesenchyme cells in r>m (M) and m>r (N) interspecies chimeras. EdU^-^/BrdU^+^ population (Q3) was used as a proxy of S phase entry rate.

